# Markerless deletion of restriction endonuclease genes in the chain-elongating bacterium *Clostridium kluyveri*

**DOI:** 10.64898/2026.12.21.775824

**Authors:** Andreas Abstreiter, Martina Schneider, Veronika Burgmaier, Simon Burzin, Aline Schöllkopf, Dirk Weuster-Botz, Wolfgang Liebl, Armin Ehrenreich

**Author notes:** Corresponding author: Armin Ehrenreich, Chair of Microbial Physiology, Technical University of Munich, Weihenstephaner Berg 3, 85354 Freising, Germany.

## Abstract

Carbon chain elongation offers great potential for sustainable production of high-value chemicals from synthesis gas. *Clostridium kluyveri*, which performs reverse β-oxidation, is a promising microorganism for this purpose, but its product yields must be improved by metabolic engineering to compete with petrochemical processes. However, no genetic tools for markerless genome-editing are available for this microorganism.

In this study, we established a set of genetic tools for efficient markerless genome-editing of *C. kluyveri*. We identified a dominant type II restriction-modification system and established *in vivo* methylation by expression of its associated methylase CKL_2671 to achieve reliable triparental conjugation of *C. kluyveri*. Suitable origins of replication for *C. kluyveri* were identified and promoters of different strength were characterized using promoter-fusions with the fluorescence-activating and absorption-shifting tag (FAST). Following the characterization, suitable regulatory elements were used for two markerless genome-editing systems, one based on 5-fluorocytosine counterselection and the other based on an inducible Cas9 system.

These editing methods allowed the construction of markerless knockouts of *ckl_2596*, *ckl_2670*, and *ckl_3240*, encoding endonucleases of type I, type II and type III restriction-modification systems, respectively. Notably, deletion of *ckl_2670* resulted in a conjugation efficiency of 2.66 % transconjugants per viable recipient. This genetically accessible strain together with the established genome-editing provides a robust platform for genome engineering of *C. kluyveri*.

**Keypoints:**

- Identification of a highly active type II restriction-modification (RM) system
- Establishment of markerless genome-editing methods for *Clostridium kluyveri*
- Deletion of type II RM system associated endonuclease led to strongly improved conjugation efficiency

## Introduction

Sustainable production of platform chemicals and high-value products through microbial fermentation is of increasing scientific and industrial interest. In particular, bacterial fermentation of waste-derived and regenerative feedstocks offers substantial potential to replace products currently synthesized by petrochemical processes (García et al. 2011; Kim et al. 2026)

Carbon chain elongation by microbial metabolism, in which short-chain carboxylic acids are converted to medium-chain carboxylic acids (MCCAs), is particularly attractive because it enables synthesis of valuable platform chemicals (Spirito et al. 2014). When combined with other microorganisms, the product spectrum can be expanded considerably (Cui et al. 2021). Especially promising is the co-cultivation of carbon chain-elongating bacteria with gas-fermenting microorganisms such as *Clostridium ljungdahlii* or *Clostridium carboxidivorans*, because they can use synthesis gas (syngas; a mixture of H_2_, CO_2_, and CO) as carbon source. Syngas can be produced from various waste streams (Henstra et al. 2007) and is formed as an off-gas in steel production (Liu et al. 2021). As the steel industry is a major contributor to global CO_2_ emissions (Liu et al. 2021), proper treatment and utilization of waste gases could help to reduce its CO_2_ footprint.

The highly interesting metabolism of *C. kluyveri*, a strictly anaerobic, secondary fermenting microorganism, has been studied since its initial description in 1937 by H. A. Barker (Barker 1937). New insights from genome analysis established it as a model microorganism for chain elongation (Seedorf et al. 2008). In this context, a stable co-culture of *C. kluyveri* and *C. carboxidivorans* monitored via fluorescence *in situ* hybridization has been established producing 1-butanol and 1-hexanol from syngas in stirred tank bioreactors with continuous gassing, outperforming the monoculture of *C. carboxidivorans* (Schneider et al. 2021; Bäumler et al. 2022; Bäumler et al. 2023). Even though initial reports on plasmid-based expression have been published (Schlaiß et al. 2026; Agena et al. 2026), more sophisticated genetic tools for *C. kluyveri* are largely missing. However, markerless genome-editing is required to systematically investigate gene function through targeted genetic modifications and subsequent phenotype characterization, which allows deeper insights into its metabolism and improvement of strain performance.

Reliable transfer of foreign DNA into microorganisms is a prerequisite for the development of genome-editing tools. Triparental conjugation combined with *in vivo* methylation has proven to be a reliable method for DNA transfer and has been successfully applied to related species (Des Purdy et al. 2002; Lesiak et al. 2014; Schöllkopf et al. 2025). When using an appropriate conjugational system, it allows reproducible introduction of plasmids of varying size, although stable plasmid maintenance is typically achieved by antibiotic selection, which is not applicable for large-scale industrial processes.

Modern genome-editing technologies offer solutions to these limitations. Allele-coupled exchange (ACE) relies on homologous recombination and allows markerless genome modifications (Minton et al. 2016). This strategy requires counterselection of the plasmid after the homologous recombination. Several counterselection methods have been established in other Gram-positive microorganisms, including 5-fluorocytosine (5-FC) based counterselection in *Bacillus licheniformis* (Kostner et al. 2017) and various clostridia such as *Clostridium saccharobutylicum* and *Clostridium cellulovorans* (Huang et al. 2018; Almeida et al. 2025). More recently, Cas9-based editing approaches have been developed for several clostridial species, demonstrating high efficiency (Huang et al. 2016; Schöllkopf et al. 2025). A major barrier to introduce foreign DNA is the presence of restriction–modification (RM) systems, which primarily act as bacterial defense mechanisms, and are classified into four types (Roberts et al. 2003). Due to their DNA restriction activity, RM systems strongly limit the uptake of foreign DNA (Raleigh and Brooks 1998). In many Gram-positive bacteria, wild type strains cannot be transformed without strategies such as *in vivo* methylation to bypass restriction barriers (Mermelstein and Papoutsakis 1993).

In this study, we established a comprehensive set of genetic tools for *C. kluyveri*. We first achieved genetic accessibility through *in vivo* methylation-based triparental conjugation. Then, we established two genome-editing methods using different counterselection strategies, a 5-FC counterselection-based method and a Cas9-based method. For this, it was important to analyze Gram-positive replicons and to characterize heterologous promoters in *C. kluyveri*. To overcome the restriction barrier for foreign DNA, we used our new genome-editing method to delete three RM systems bioinformatically predicted in the genome sequence of *C. kluyveri*, a type I, type II, and type III RM system. By this strategy, we sought to increase the conjugation efficiency in the restriction-deficient strains and to provide an accessible platform strain for future metabolic engineering of *C. kluyveri*.

## Material and Methods

### Bacterial strains and growth conditions

*Clostridium kluyveri* DSM 555 was used for physiological studies and to construct genetically modified strains. All strains used in this study are listed in Table 1. *C. kluyveri* was cultivated under strictly anaerobic conditions at 37 °C using TM4040 medium (MOPS, 20 g L^-1^; di-sodium succinate x 6 H_2_O, 24.7 g L^-1^; potassium acetate, 6.4 g L^-1^; NaCl, 2 g L^-1^; NH_4_Cl, 2.5 g L^-1^; KCl, 0.25 g L^-1^; KH_2_PO_4_, 0.25 g L^-1^; MgSO_4_ x 7 H_2_O, 0.5 g L^-1^; CaCl_2_ x 2 H_2_O, 0.1 g L^-1^; Na-resazurin solution (0.1 % (w/v)), 0.5 mL L^-1^; yeast extract, 0.5 g L^-1^; trace mineral solution, 10 mL L^-1^; vitamin solution, 10 mL L^-1^; ethanol, 14.6 mL L^-1^; L-cysteine HCl x H_2_O, 1 g L^-1^; NaHCO_3_ (1 M), 20 mL L^-1^; headspace filled with N_2_/CO_2_ (80/20)) modified from Tanner medium (Tanner 2007). Trace mineral solution (Nitrilotriacetic acid, 2 g L^-1^; MnSO_4_ x H_2_O, 1 g L^-1^; Fe(NH_4_)_2_ (SO_4_)_2_ x 6 H_2_O, 0.8 g L^-1^; ZnSO_4_ x 7 H_2_O, 1 mg L^-1^; CuCl_2_ x 2 H_2_O, 20 mg L^-1^; CoCl_2_ x 6 H_2_O, 0.2 g L^-1^; NiCl_2_ x 6 H_2_O, 20 mg L^-1^; Na_2_WO_4_ x 2 H_2_O, 20 mg L^-1^; Na_2_MoO_4_ x 2 H_2_O, 20 mg L^-1^; Na_2_SeO_3_ x 5 H_2_O, 20 mg L^-1^) and vitamin solution (Pyridoxine HCl, 10 mg L^-1^; Thiamine HCl, 5 mg L^-1^; Riboflavin, 5 mg L^-1^; Calcium pantothenate, 5 mg L^-1^; α-Lipoic acid, 5 mg L^-1^; 4-Aminobenzoic acid, 5 mg L^-1^; Nicotinic acid, 5 mg L^-1^; Vitamin B_12_, 5 mg L^-1^; D-Biotin, 2 mg L^-1^; Folic acid, 2 mg L^-1^; 2-Mercaptoethanesulfonic acid, 2 mg L^-1^) were also modified from Tanner medium (Tanner 2007). Strain handling was done in an anaerobic tent in a N_2_/H_2_ (96/4) atmosphere. Cultivation was performed either in Hungate tubes sealed with butyl rubber stoppers, or on agar plates supplemented with 1.0 – 1.5 % agar (Carl Roth GmbH, Karlsruhe, Germany) in anaerobic jars filled with N_2_/CO_2_ (80/20) and AnaeroGen^TM^ 2.5L sachets (Thermo Scientific^TM^ Oxford^TM^, United Kingdom) to maintain anaerobic conditions. *E. coli* strains were cultivated in 5 mL LB medium at 37 °C in test tubes, in rotary shakers at 180 rpm. Appropriate antibiotics for plasmid-selection and strain-counterselection of *C. kluyveri* and *E. coli* were added at the following concentrations: chloramphenicol 25 µg mL^-1^, tetracycline 10 µg mL^-1^, colistin 20 µg mL^-1^ and thiamphenicol 10 µg mL^-1^. For long-term storage, *C. kluyveri* liquid cultures were supplemented with glycerol and L-cysteine HCl x H_2_O to final concentrations of 25 % (v/v) and 0.025 %, respectively, and stored at −80 °C. Cell growth was monitored via optical density at 600 nm (OD_600_) using a spectrophotometer (Jenway 7310; Jenway, Staffordshire, United Kingdom) or with a MacFarland densitometer (McF; DEN-1B Densitometer; Grant Instruments, Royston, United Kingdom).

**Table 1.** Strains used and constructed in this study.

| **Strains** | **Relevant characteristics** | **Sources** |
|---|---|---|
| ***Clostridium kluyveri* DSM 555<sup>T</sup>** | Type strain DSM 555 | DSMZ |
| ***Clostridium kluyveri* Δ*ckl_2596*** | Δ*ckl_2596* | This study |
| ***Clostridium kluyveri* Δ*ckl_2670*** | Δ*ckl_2670* | This study |
| ***Clostridium kluyveri* Δ*ckl_3240*** | Δ*ckl_3240* | This study |
| ***Escherichia coli* TOP10** | F-*mcrA* Δ(*mrr-hsd*RMS-*mcr*BC) Φ80*Lac*ZΔM15 *ΔlacX74* *rec*A1 *ara*D139 Δ(*araleu*) 7697 *gal*U *gal*K *rps*L (Str<sup>R</sup>) *end*A 1 *nup*G | Thermo Fisher Scientific |
| ***Escherichia coli* CA434** | Carries the R702 plasmid | Des Purdy et al. (2002) |

### General DNA techniques

Standard molecular biological procedures were conducted using commercially available kits and enzymes as described by the manufacturers. PCR fragments for cloning and sequencing were amplified with the Q5 High-Fidelity DNA polymerase (New England Biolabs, Ipswich, MA, USA). For analytical purposes, the Phire II Hot Start DNA polymerase (Thermo Fisher Scientific, Waltham, MA, USA) was used. PCR products were purified with the NucleoSpin® Gel and PCR Clean-up kit (Macherey–Nagel, Düren, Germany). Plasmids from *E. coli* were isolated with the NucleoSpin® Plasmid kit (Macherey–Nagel, Düren, Germany). Genomic DNA from *C. kluyveri* was isolated using the Master Pure™ Complete DNA and RNA Purification kit (Biozym Scientific, Hessisch Oldendorf, Germany). Sanger sequencing was performed by Azenta Life Sciences (Griesheim, Germany). Oligonucleotides were purchased from Sigma-Aldrich Chemie (Taufkirchen, Germany).

### Vector construction

All plasmids and primers used in this study are listed in Table 2 and Table 3, respectively. The expression strength of promoters was determined using vectors described previously (Schöllkopf et al. 2025). Additionally, a new vector (pMTL83155_Cac-adhE2) was constructed by exchanging the promoter via restriction-based cloning. Required *NotI* and *NdeI* restriction sites were added to the promoter using overlapping PCR primers. The genome-editing vector for 5-fluorocytosine-based counterselection pAA12 is based on the vector pChN (Huang et al. 2018). The Gram-positive replicon pCD6 from pMTL84151 (Heap et al. 2009) was added and the *codBA* promoter region was exchanged for the uracil-phosphoribosyltransferase promoter P_upp_ from *C. ljungdahlii* using NEBuilder (New England Biolabs, Ipswich, MA, USA). The Cas9-based genome-editing vector pAcrCas9 (Schöllkopf et al. 2025) was prepared for the target genes by exchanging the seed sequence using overlapping primers and *SalI* restriction based cloning. The seed region for sgRNAs was identified using CRISPy-web 2.0 (Blin et al. 2020). Homologous regions for ACE in both genome-editing systems were amplified from *C. kluyveri* DSM 555 gDNA and assembled with the plasmids using NEBuilder (New England Biolabs, Ipswich, MA, USA) with at least 21 bp overlap. Ligation products and plasmids were transformed into *E. coli* TOP10 via heat shock. All plasmids were purified and then sequenced by Genewiz Germany (Leipzig, Germany).

**Table 2.** Plasmids used and constructed in this study.

| **Plasmid** | **Relevant characteristics** | **Sources** |
|---|---|---|
| **pMTL82151** | pBP1, *catP*, ColE1, oriT, *traJ*, MCS | Heap et al. (2009) |
| **pMTL83151** | pCB102, *catP*, ColE1, oriT, *traJ*, MCS |  |
| **pMTL84151** | pCD6, *catP*, ColE1, oriT, *traJ*, MCS |  |
| **pMTL85151** | pIM13, *catP*, ColE1, oriT, *traJ*, MCS |  |
| **pMTL87151** | pUB110, *catP*, ColE1, oriT, *traJ*, MCS | Synthetic Biology Research Centre, University of Nottingham (SBRC) |
| **pMTL88151** | p19, *catP*, ColE1, oriT, *traJ*, MCS |  |
| **pMTL89151** | pAMβ1, *catP*, ColE1, oriT, *traJ*, MCS |  |
| **pCKL_2314** | p15A, *tetR*, P<sub>T7</sub> + *ckl_2314* | This study |
| **pCKL_2671** | p15A, *tetR*, P<sub>T7</sub> + *ckl_2671* |  |
| **pCKL_3239** | p15A, *tetR*, P<sub>T7</sub> + *ckl_3239* |  |
| **pMTL83155** | pCB102, *catP*, ColE1, oriT, *traJ*, FAST gene | Synthetic Biology Research Centre, University of Nottingham (SBRC) |
| **pMTL83155_Clju-upp** | pCB102, *catP*, ColE1, oriT, *traJ*, FAST gene, P<sub>upp</sub> (*C. ljungdahlii*) | Schöllkopf et al. (2025) |
| **pMTL83155_Csporo-fdx** | pCB102, *catP*, ColE1, oriT, *traJ*, FAST gene, P<sub>fdx</sub> (*C. sporogenes*) |  |
| **pMTL83155_Cac-araE** | pCB102, *catP*, ColE1, oriT, *traJ*, FAST gene, P<sub>araE</sub> (*C. acetobutylicum*) |  |
| **pMTL83155_Csa-fdx** | pCB102, *catP*, ColE1, oriT, *traJ*, FAST gene, P<sub>fdx</sub> (*C. saccharobutylicum*) |  |
| **pMTL83155_RS** | pCB102, *catP*, ColE1, oriT, *traJ*, FAST gene, RS |  |
| **pMTL83155_Cac-thl** | pCB102, *catP*, ColE1, oriT, *traJ*, FAST gene, P<sub>thl</sub> (*C. acetobutylicum*) | This study |
| **pMTL83155_Cac-adhE2** | pCB102, *catP*, ColE1, oriT, *traJ*, FAST gene, P<sub>adhE2</sub> (*C. acetobutylicum*) |  |
| **pAA12_ Δ2596** | pCD6, *catP*, pBR322, oriT, *traJ*, P<sub>upp</sub> + *codBA*, *ckl_2596* flanking regions |  |
| **pAA12_ Δ2670** | pCD6, *catP*, pBR322, oriT, *traJ*, P<sub>upp</sub> + *codBA*, *ckl_2670* flanking regions |  |
| **pAA12_ ΔRMII** | pCD6, *catP*, pBR322, oriT, *traJ*, P<sub>upp</sub> + *codBA*, *ckl_2670* + *ckl_2671* flanking regions |  |
| **pAcrCas9_ Δ2670** | p19, *catP*, pBR322, oriT, *traJ*, P<sub>RS</sub> + *cas9*, P<sub>upp</sub> + *acrIIA4*, P<sub>araE</sub> + sgRNA, *ckl_2670* flanking regions |  |
| **pAcrCas9_ Δ3240** | p19, catP, pBR322, oriT, *traJ*, P<sub>RS</sub> + *cas9*, P<sub>upp</sub> + *acrIIA4*, P<sub>araE</sub> + sgRNA, *ckl_3240* flanking regions |  |
| **pAcrCas9** | p19, catP, pBR322, oriT, *traJ*, P<sub>RS</sub> + *cas9*, P<sub>upp</sub> + *acrIIA4*, P<sub>araE</sub> + sgRNA | Schöllkopf et al. (2025) |
| **pChN** | *catP*, pBR322, oriT, *traJ*, P<sub>clpB</sub> + *codBA* | Huang et al. (2018) |

**Table 3.**
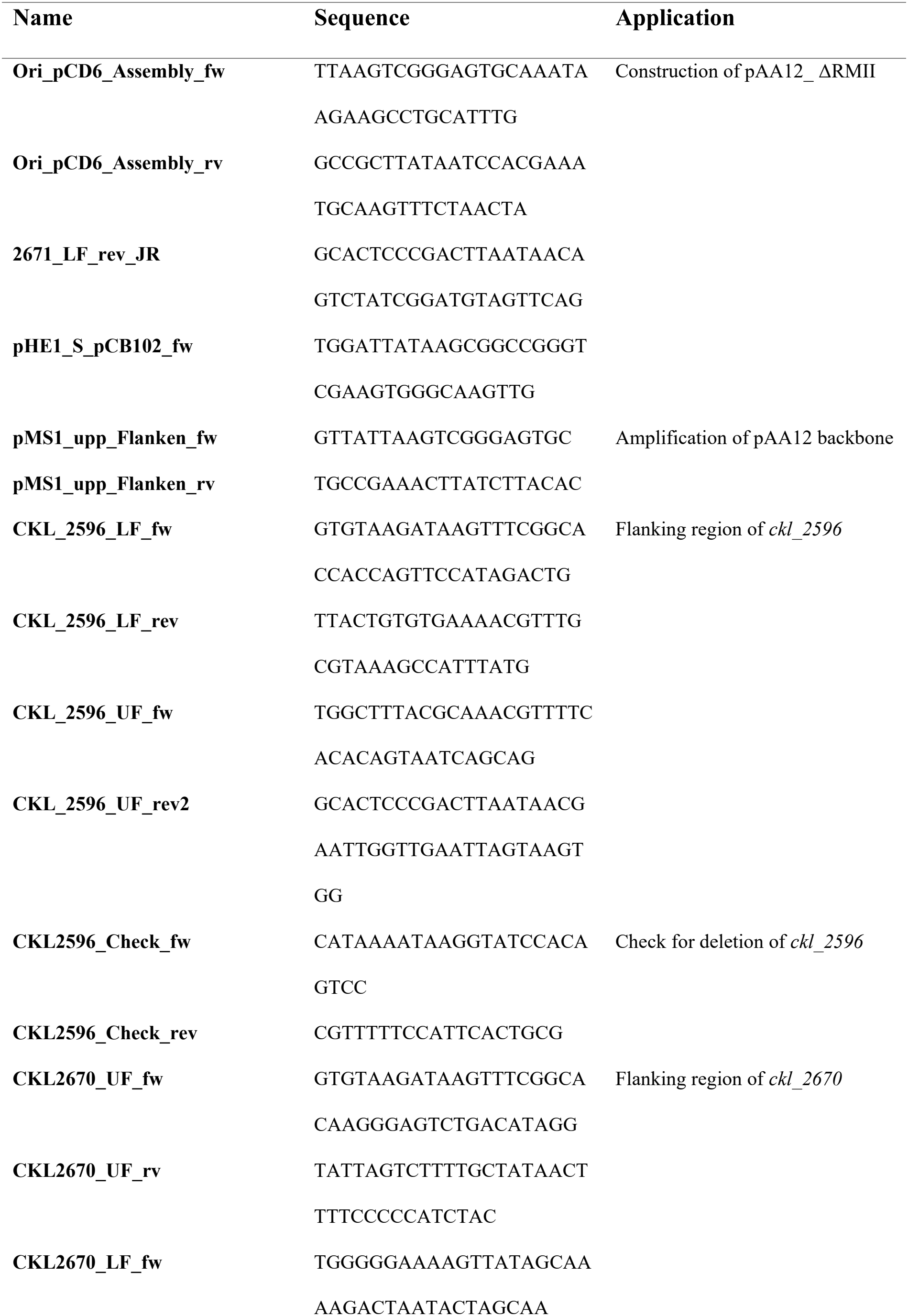
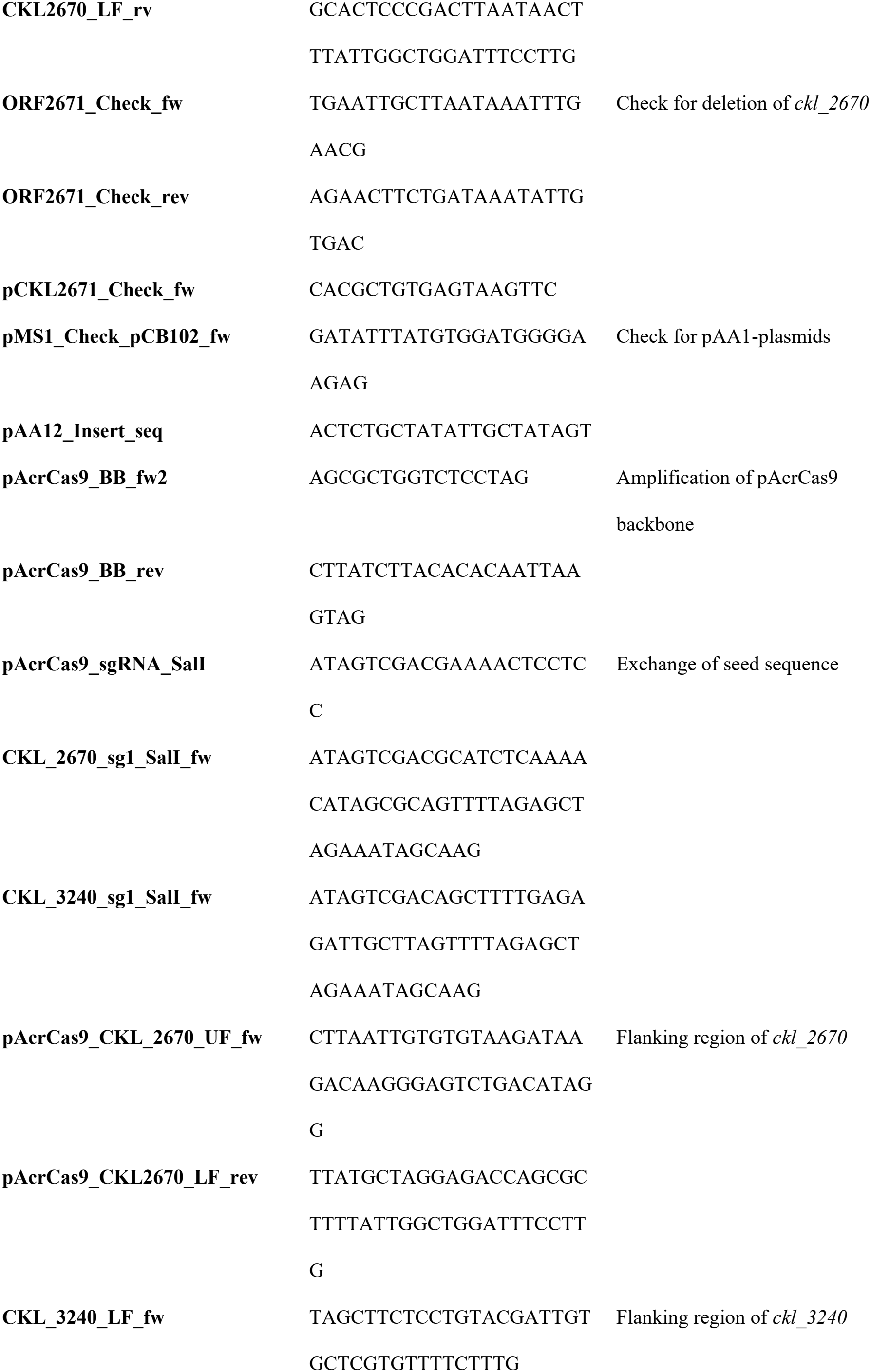
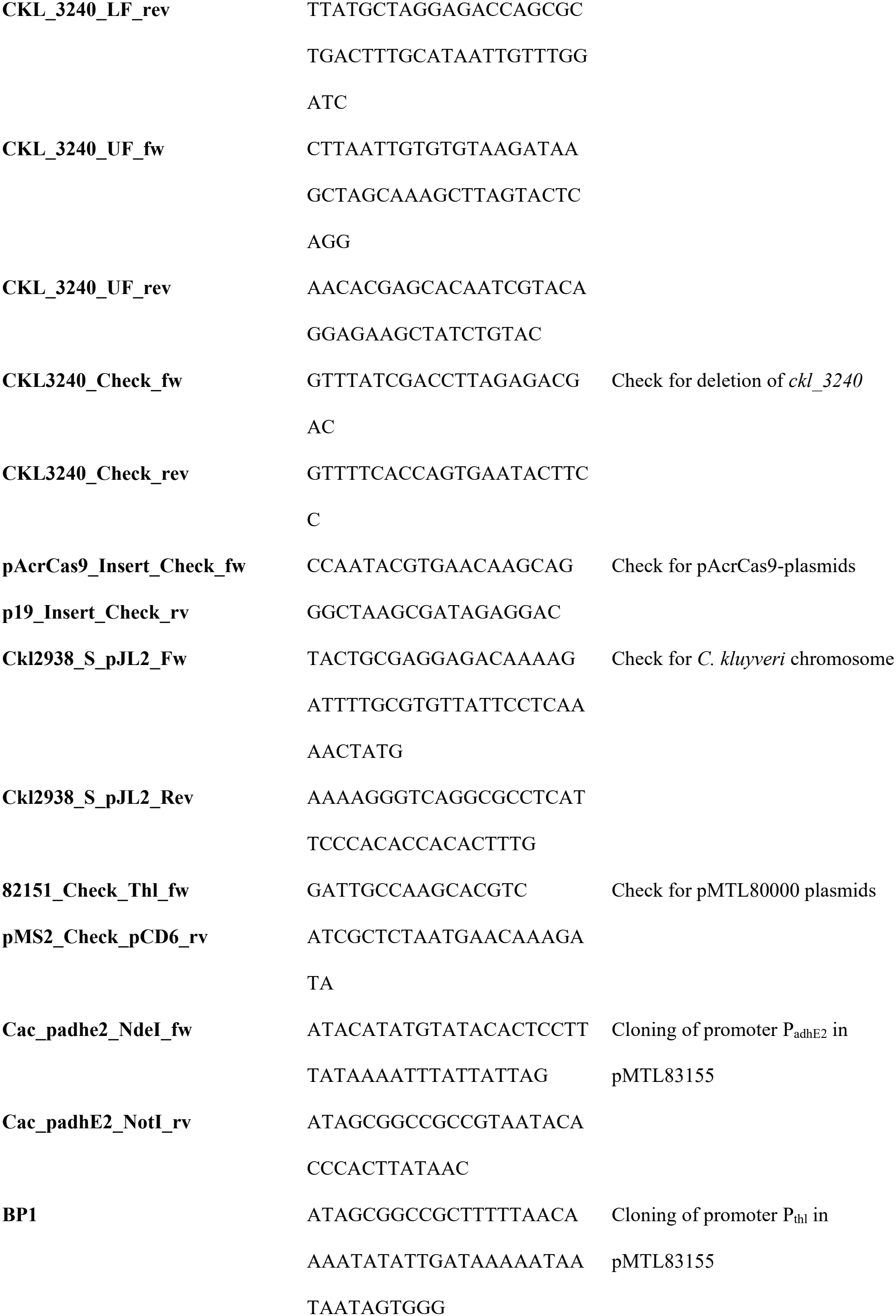
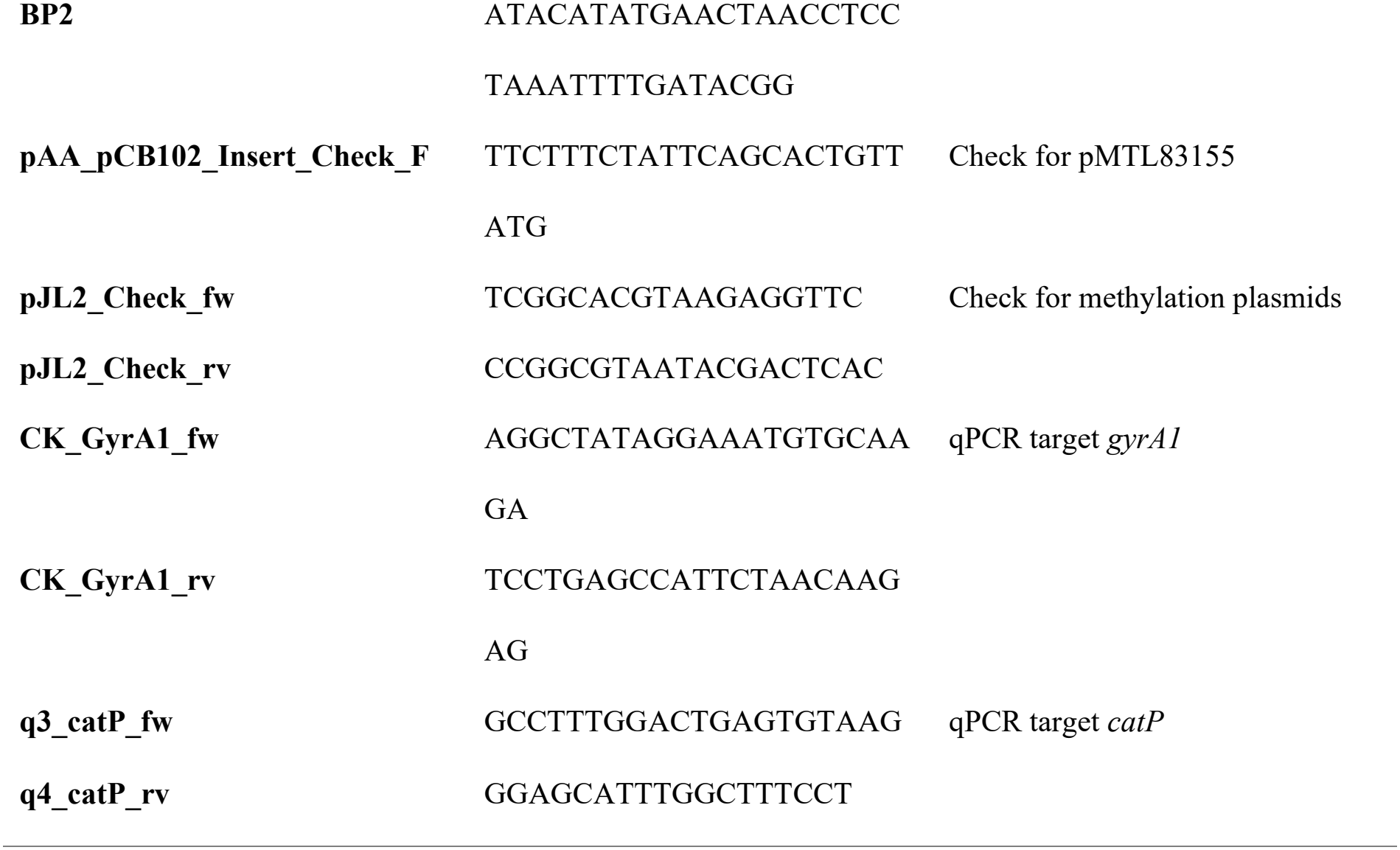
Primers used in this study.

### Triparental conjugation

DNA was introduced into *C. kluyveri* via triparental conjugation paired with *in vivo* methylation. *C. kluyveri* cultures were inoculated from pre-cultures from glycerol stocks and incubated overnight at 37 °C to an OD_600_ of approximately 0.5. *E. coli* CA434 was used as the helper strain, while *E. coli* TOP10 carrying the plasmid of interest and the methylation plasmid pCKL2671 served as donor strain. *E. coli* pre-cultures were transferred to fresh LB medium containing appropriate antibiotics to an OD_600_ of 0.1 and grown at 37°C and 180 rpm until an OD_600_ of 0.5 was reached. 1 ml of each *E. coli* culture (volume adjusted to OD_600_ = 0.5) was harvested aerobically and washed twice with 1xPBS. Every donor strain was mixed with a helper strain, and pellets were transferred to the anaerobic tent. 250 µl of *C. kluyveri* cell suspension adjusted to an OD_600_ = 0.5 was added to each pellet, cells were carefully resuspended and applied on mating plates (TM4040 with 5 g L^-1^ yeast extract and 0.45 g L^-1^ glucose) in six evenly distributed droplets. Mating plates were incubated anaerobically (N_2_ atmosphere) at 37 °C for 48 hours. Then, cells were harvested from mating plates and resuspended in TM4040 medium. Depending on the expected conjugation efficiency, either the whole cell suspension or appropriate dilutions were plated on TM4040 selection agar containing 10 µg mL^-1^ thiamphenicol to select for the transferred plasmid and 20 µg mL^-1^ colistin to counter-select against residual *E. coli* donor cells. Colonies displaying the characteristic morphology of *C. kluyveri* were tested for plasmid uptake via PCR using the Phire II Hot Start DNA polymerase (Thermo Fisher Scientific, Waltham, MA, USA) with pretreated colony biomass (resuspended in 1xTE buffer; Proteinase K, 0.25 µg µL^-1^; 65 °C, 10 min; 100 °C, 5 min) as template. The same colony biomass was consistently used for an additional PCR targeting a genomic locus of *C. kluyveri* using the respective check primers for the deletion constructs described in this study. For most strains, primers targeting the type II RM system locus were used. Primers targeting the type I and type III RM system were only used when the corresponding deletion plasmids had been transformed. The expected wild type PCR product served as additional criterion to confirm the identity of the recovered colonies. Colistin selection was maintained for at least one subsequent passage of the recovered transconjugants.

For determination of conjugation efficiency, donor strains either with or without methylation plasmid were used. The efficiency was calculated as positive transconjugants per viable recipient cell and is reported as percentage. For plate counting, only plates containing 15 – 300 colonies were included in the analysis, consistent with the range recommended by the U.S. Food and Drug Administration (2025). Experiments in which no transconjugants were detected were considered below the limit of detection (LOD) and reported as not detected (ND). Statistical analysis of conjugation efficiencies was performed using one-way analysis of variance (ANOVA), followed by Bonferroni correction for multiple pairwise comparisons. A Bonferroni-corrected significance threshold of *p* < 0.0083 was applied. The conjugation efficiencies of *C. kluyveri Δckl_2670* strain with and without prior *in vivo* methylation were compared using an unpaired two-tailed Student’s *t*-test. A *p*-value < 0.05 was considered statistically significant for this comparison.

### Characterization of *in vivo* methylation using an *in vitro* restriction assay

Restriction activity of *C. kluyveri* was examined using a modified *in vitro* cell-free extract assay (Whitehead and Brown 1985; Yang et al. 2016). To prepare the cell-free extract (CFE), a 50 mL overnight culture of *C. kluyveri* DSM 555 was harvested in mid-exponential phase (OD_600_ = 0.5 – 0.6) by centrifugation, washed once and resuspended in 500 µl of lysis buffer (10 mM Tris-HCl; pH 8.0; 1 mM EDTA; 10 mM β-mercaptoethanol). Cells were disrupted with glass beads (Ø 0.1 mm; Carl Roth, Karlsruhe, Deutschland) in the FastPrep®-24 (MP Biomedicals, Irvine, USA) by shaking three times at 4.0 m s^-1^ for 30 s each. Beads and cell debris were removed by centrifugation (16,550 x g, 30 min, 4 °C). The supernatant was supplemented with 25 µl of 1 M NaCl, incubated on ice and centrifuged again (16,550 x g, 10 min, 4°C). Then, the cell extract was mixed with sterile glycerol to a final concentration of 50 % (v/v) and stored at −20 °C. Protein concentration was measured with the Bradford Plus Protein Assay Kit (Thermo Fisher Scientific, Waltham, MA, USA). Before use, 50 µl of CFE were mixed with 5 µl bovine serum albumin (10 mg mL^-1^; Thermo Fisher Scientific, Waltham, MA, USA).

Plasmid pMTL82151 was used to test restriction, either unmethylated or *in vivo* methylated using the plasmids pCKL_2314, pCKL_2671 and pCKL_3239 respectively. Restriction reactions (1 µg template DNA, 4 µl CFE, 2 µl 10x FAST Digest buffer (Thermo Fisher Scientific, Waltham, MA, USA), and nuclease-free water to 20 µl) were incubated for up to 4 h in a thermocycler at 37 °C and visualized by gel electrophoresis (agarose 0.8 % (w/v)).

### 5-Fluorocytosine minimal inhibitory concentration

The applicability of 5-fluorocytosine (5-FC) counterselection in the *C. kluyveri* wild type strain was tested by inoculating the strain in liquid and on solid medium supplemented with either 5-FC ranging from 0 to 500 µg mL^-1^ or 5-fluorouracil (5-FU) ranging from 0 to 180 µg mL^-1^ and growth was evaluated.

The minimal inhibitory concentration (MIC) of 5-FC for *C. kluyveri* carrying the *codBA* counterselection-genes was tested in liquid TM4040 medium. The medium was supplemented with 10 µg mL^-1^ thiamphenicol and increasing 5-FC concentrations ranging from 0 to 200 µg mL^-1^. *C. kluyveri* carrying pAA12_ΔRMII, which was initially designed for deletion of *ckl_2670* and *ckl_2671* of the type II RM system, was inoculated and growth was measured. The wild type strain served as a control, cultivated without thiamphenicol.

### Plasmid segregational stability assay

To identify functional origins of replication and assess their segregational stability, *C. kluyveri* was transformed with the vectors pMTL82151, pMTL83151, pMTL84151, pMTL87151, pMTL88151 and pMTL89151 via triparental conjugation. The resulting strains were cultivated in TM4040 medium containing 10 µg mL^-1^ thiamphenicol for 48 h. Subsequently, 100 µl were transferred to and cultivated in antibiotic-free TM4040 medium five successive times for 48 h. A serial dilution was prepared for every passage, and 10^-4^ and 10^-5^ dilutions were plated on TM4040 agar without antibiotics. Resulting single colonies were picked and replica-plated onto TM4040 agar with and without thiamphenicol. The percentage of thiamphenicol-resistant clones from three biological replicates was used as an indicator of plasmid stability.

### Quantitative PCR for determination of plasmid copy number

Real-time quantitative PCR (qPCR) was used to estimate the plasmid copy number according to the method given for *C. cellulovorans* (Almeida et al. 2025). The *catP* gene was targeted on the plasmid, while *gyrA1* was used as chromosomal reference gene. Primers were designed using the online tool PrimerQuest™ (IDT, Coralville, USA) for an amplicon size of around 100 bp (Table 3). The qPCR was performed with SsoAdvanced™ Universal SYBR® Green Supermix (Bio-Rad, Hercules, USA) in a Bio-Rad® CFX96™ cycler using the following protocol: 98 °C for 3 min; 40 cycles of 98 °C for 10 s, 64.5 °C for 10 s and 60.0 °C for 15 s with fluorescence measurement. Samples of *C. kluyveri* liquid cultures carrying one plasmid of the pMTL80000 plasmid series were taken in mid-exponential growth phase, followed by gDNA purification. Measurements were conducted in biological triplicates and technical triplicates. The absence of nonspecific products was verified by melt curve analysis. Plasmid copy number and PCR efficiency calculation were adopted from the methodology previously described by Almeida et al. (2025). First an external standard curve of cycle threshold (Ct) against the logarithm of input amplicon number was created for *catP* with every plasmid tested and *gyrA1* on the chromosome. For the *catP* assays, serial dilutions ranging from 0.5 pg to 5 ng of DNA were used, whereas 0.5 pg to 50 ng of DNA was used for the *gyrA1* assay.

The amplification efficiency was calculated from the slope of each standard curve, resulting in amplification efficiencies of 96.5 %, 98.1 %, 99.9 %, 102.8 %, 87.7 % and 101.9 % for *catP* on pMTL82151, pMTL83151, pMTL84151, pMTL87151, pMTL88151 and pMTL89151, respectively, and 96.0 % for *gyrA1* on the chromosome.

The standard curves were used to determine the amplicon copy numbers of each sample based on the measured Ct-values. The final plasmid copy number was calculated by dividing the number of plasmid amplicon by the number of chromosome amplicon.

### Promoter characterization using FAST reporter assay

This method is based on the protocol described before (Schöllkopf et al. 2025) and uses the fluorescence-activating and absorption-shifting tag (FAST) first described by Plamont et al. (2016). *C. kluyveri* strains carrying pMTL83155 as vector control or plasmid variants with promoter-FAST fusion reporter constructs were grown in TM4040 medium supplemented with 10 µg mL^-1^ thiamphenicol. For the strain harboring pMTL83155_RS, the inducer theophylline was added at concentrations from 0 - 20 mM. Cells were harvested in mid-exponential phase, washed twice in PBS and resuspended in PBS to an OD_600_ of 3. For fluorescence measurement, the cells were mixed with an equal amount of 10 µM ^TF^Coral fluorogen solution (The Twinkle Factory, Paris, France) in a black 96-well plate. At an excitation wavelength of 518 nm and emission wavelength of 600 nm samples were measured in technical and biological triplicates in a SPECTROstar Omega microplate reader (BMG Labtech, Ortenberg, Germany). Subsequently, OD_600_ was determined and fluorescence intensity was normalized to the cell density (FLU/OD_600_). Expression strength of promoters is given as fold change compared to the strain carrying the pMTL83155 control plasmid. The activity of each promoter was compared with the reference value of 1 for each independent experiment. During data analysis technical replicates were first averaged within each biological replicate. The resulting values were then used to calculate the mean and error. Significance calculation was performed with a one-sample *t*-test using GraphPad Prism version 10.6.1 for Windows (GraphPad Software, Boston, MA, USA), followed by Bonferroni correction for multiple pairwise comparisons. A Bonferroni-corrected significance threshold of *p* < 0.0083 was applied.

### Procedure for the construction of chromosomal deletion strains

Genome-editing vectors were introduced into *C. kluyveri* via triparental conjugation. Plasmid uptake was confirmed by colony PCR. For 5-FC based genome-editing, transconjugants were inoculated into liquid TM4040 medium and passaged for up to five times under alternating selective (10 µg mL^-1^ thiamphenicol) and non-selective conditions. PCR on the target locus was performed after each passage to identify clones with the deletion allele, indicating successful homologous recombination. For curing the plasmid, clones showing a strong deletion band were plated on TM4040 agar containing 100 µg mL^-1^ 5-FC. For Cas9-based editing, colonies were streaked on TM4040 agar containing 10 µg mL^-1^ thiamphenicol and 10 mM theophylline for induction of Cas9 translation. Clones with the deletion allele identified by colony PCR were streaked on TM4040 plates for plasmid curing. Resulting colonies from both genome-editing systems were tested for thiamphenicol sensitivity via replica plating and the deletion genotype was checked via PCR on the target locus. Colonies exhibiting thiamphenicol sensitivity and deletion genotype were confirmed by sequencing the target region. Plasmid loss was confirmed by the absence of an amplicon product in an analytical PCR reaction.

## Results

### Plasmid transfer using *in vivo* methylation based triparental conjugation

Reliable DNA transfer is required to establish efficient genome-editing via allele-coupled exchange (ACE) in *C. kluyveri.* Bacterial defense mechanisms, like restriction-modification (RM) systems, can limit the uptake of foreign DNA (Vasu and Nagaraja 2013), as demonstrated for *C. kluyveri* (Schlaiß et al. 2026; Agena et al. 2026). Using the Restriction Enzyme Database (REBASE) (Roberts et al. 2023) we identified components of several putative RM systems, including type I (n = 1), type II (n = 12) and type III (n = 1), in *C. kluyveri* DSM 555. Protection against the RM-mediated restriction can be achieved by *in vivo* methylation of the donor DNA (Schlaiß et al. 2026; Agena et al. 2026). Consistently, we selected genes of three methyltransferases to test their ability to prevent *in vitro* digestion. The first, *ckl_3239*, is part of the only identified type III RM system; the second, *ckl_2671*, belongs to the only identified type II RM system with separate methyltransferase and endonuclease genes and an associated control protein; and the third, *ckl_2314*, appears to be a stand-alone methyltransferase, but was predicted by REBASE. As several type II-associated methyltransferases without identified cognate endonuclease were predicted, *ckl_2314* was selected as a representative gene.

For expression we used the pJL2 methylation vector (Lesiak et al. 2014) as backbone but exchanged the genes *hsdM2* and *hsdS2* from *C. saccharobutylicum* with our selected methyltransferase genes to obtain the corresponding plasmids pCKL3239, pCKL2671 and pCKL2314 respectively. To evaluate the protection they provide, we performed an *in vitro* restriction assay using plasmid pMTL82151. *E. coli* strains carrying pMTL82151, with and without one of the methylation plasmids, were cultivated and plasmids were purified. Then, cell-free extract (CFE) from *C. kluyveri* DSM 555 was applied to the plasmid DNA. As the intrinsic restriction enzymes are still active in the CFE, the treatment resulted in restriction patterns that were evaluated via gel electrophoresis (Fig. 1).

**Fig. 1.**
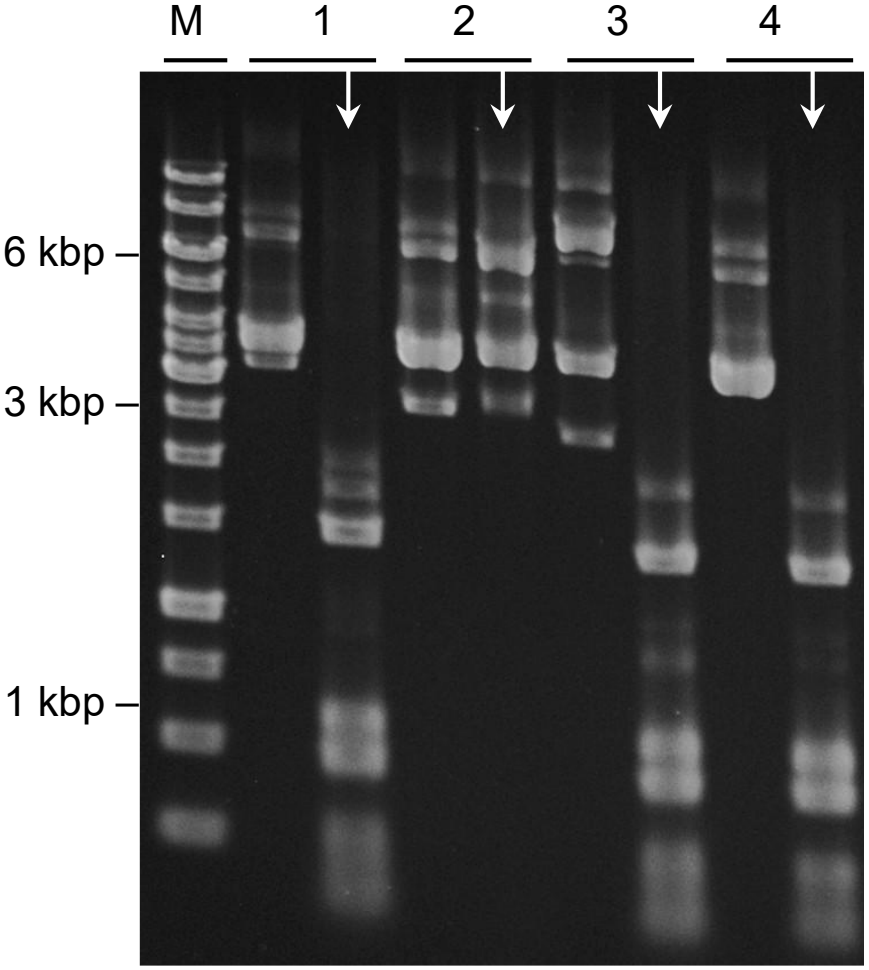
Restriction patterns of an *in vitro* cell-free extract (CFE) assay (37 °C, 4 h). Protection against restriction from CFE was tested using three methylation plasmids, pCKL_3239, pCKL_2671 and pCKL_2314. Plasmids were harvested from *E. coli* TOP10 carrying the pMTL82151 plasmid alone (control) or combined with one of the methylation plasmids. Purified plasmids were then treated with CFE (white arrows) and compared to the untreated plasmids. Evaluation was done via gel electrophoresis (120 V, 30 min, 0.8 % agarose (w/v)). *In vivo* methylation from (1) CKL_3239, (2) CKL_2671, and (3) CKL_2314. The control (4) shows plasmid pMTL82151 without *in vivo* methylation

Samples were analyzed on an agarose gel after 2 h and after 4 h of CFE treatment. Complete restriction of pMTL82151 was observed in the control without methylation (Fig. 1, lane 4). *In vivo* methylation of pMTL82151 in *E. coli* strains carrying either pCKL3239 or pCKL2314 (Fig. 1, lane 1, lane 3) did not provide sufficient protection against restriction, as pMTL82151 was fully digested by the CFE (Fig. 1, lane 1, lane 3). The methylation plasmid pCKL2671, however, provides strong protection, showing no signs of DNA degradation (Fig. 1, lane 2). Therefore, the type II RM system seems to play a dominant role in DNA restriction. Identifying the methyltransferase CKL_2671 to be able to avoid restriction allowed the development of a reliable method for DNA transconjugation into *C. kluyveri* (Schneider 2024). We integrated the *in vivo* methylation in a triparental conjugation protocol by constructing *E. coli* strains harboring the methylation plasmid in addition to the donor DNA. To establish the method, several pMTL80000 plasmids carrying different Gram-positive origins of replication (Heap et al. 2009) were initially tested as donor-plasmids: pMTL82151 (BP1), pMTL83151 (CB102), pMTL84151 (CD6), and pMTL85151 (IM13). In the first two experiments, conjugation of pMTL82151 and pMTL83151 was achieved, yielding 210 and 620 transconjugants for pMTL82151 and 75 and 227 transconjugants for pMTL83151, respectively (Schneider 2024). Transconjugation of pMTL84151 and pMTL85151 was not possible under the conditions tested. PCR amplification of the chromosomal gene *ckl_2938* and the plasmid-encoded *catP* verified successful conjugation (data not shown). The results presented up to this point were previously described in a doctoral thesis (Schneider 2024). After fine-tuning experimental parameters of the *in vivo* methylation-based triparental conjugation protocol, transconjugation of plasmids pMTL84151, pMTL87151, pMTL88151 and pMTL89151 was achieved using the final optimized protocol described in the Methods section.

### Characterization of replicons, copy number and promoter strength for rational deletion vector design

Efficient tools for genome-editing have been reported for various clostridia (Schöllkopf et al. 2025; Almeida et al. 2025; Huang et al. 2018) but not yet for *C. kluyveri*. In this study, we report two genome-editing methods for *C. kluyveri* based on ACE: a counterselection method using the cytosine derivative 5-fluorocytosine (5-FC) and an inducible Cas9-based system. As the requirements for the vector differ between the two, we characterized replicons, copy numbers and promoter strength.

First, the segregational stability of plasmids encoding different Gram-positive origins of replication was analyzed. To this end, pMTL80000 plasmids carrying various origins of replication were introduced into *C. kluyveri*. Applying the optimized protocol of *in vivo* methylation-based triparental conjugation, we created the strains *C. kluyveri* pMTL82151 (pBP1), *C. kluyveri* pMTL83151 (pCB102), *C. kluyveri* pMTL84151 (pCD6), *C. kluyveri* pMTL87151 (pUB110), *C. kluyveri* pMTL88151 (p19), and *C. kluyveri* pMTL89151 (pAMβ1). The strains were cultivated under antibiotic selection to ensure plasmid retention before undergoing five passages in selection-free medium. Determining the ratio of thiamphenicol resistant colonies after each passage was used to assess segregational stability. Plasmids pMTL82151, pMTL83151, pMTL87151 and pMTL88151 exhibited the highest stabilities, maintaining more than 90 % resistant colonies after five selection-free passages. In contrast, pMTL89151 was lost progressively over successive cultivation reaching less than 50 % resistant colonies after three selection-free passages and only 12 % after five passages. Plasmid pMTL84151 was the least stable, with less than 1 % thiamphenicol-resistant colonies after the first passage and none in passages two to five (Fig. 2).

**Fig. 2.**
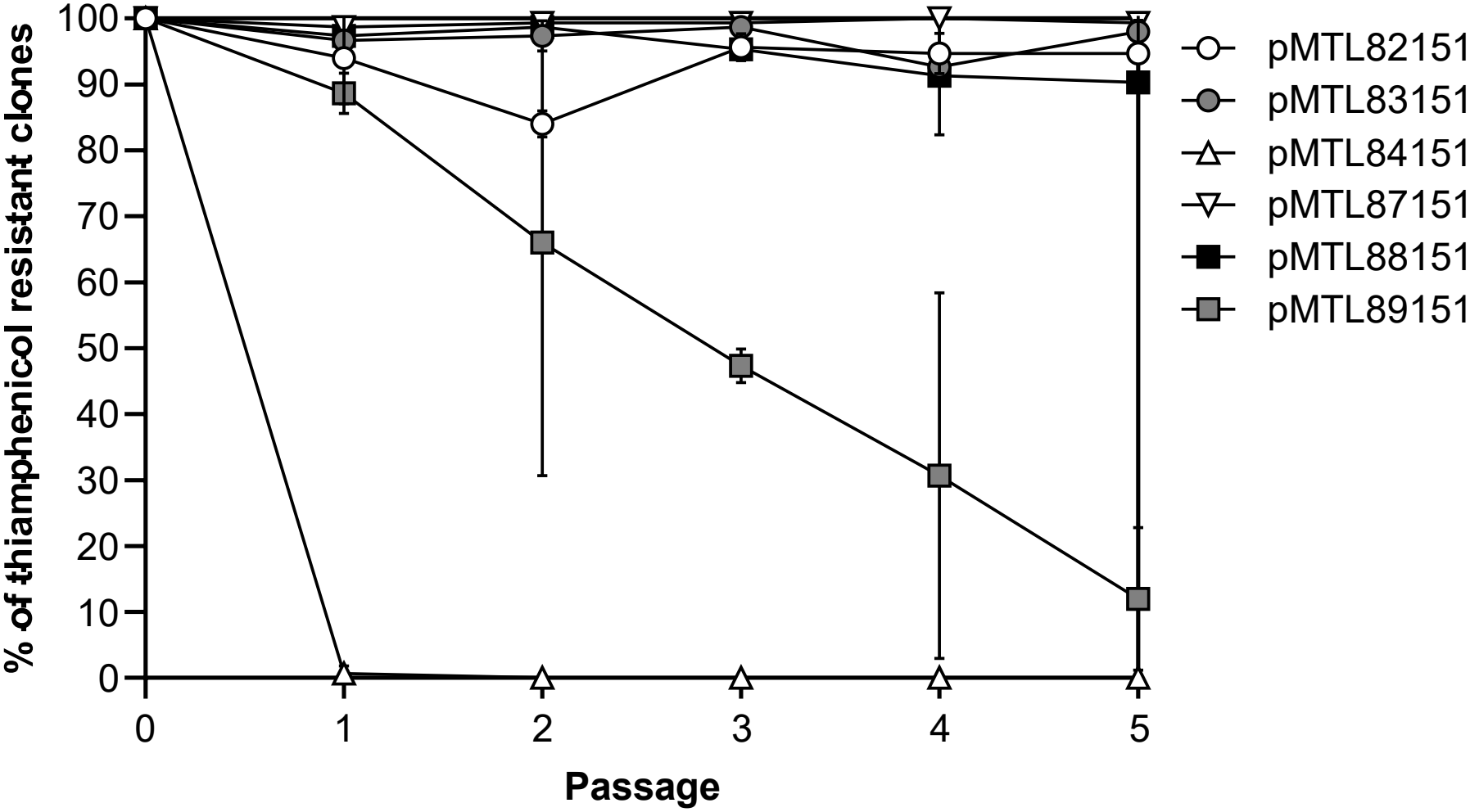
Segregational stability of different Gram-positive replicons in *C. kluyveri*. Segregational stability of different replicons was evaluated as the proportion of thiamphenicol-resistant clones from up to 50 colonies. Replicons pBP1, pCB102, pCD6, pUB110, p19 and pAMβ1 were tested using the plasmids pMTL82151, pMTL83151, pMTL84151, pMTL87151, pMTL88151 and pMTL89151, respectively. The stability was monitored over five selection-free passages. *C. kluyveri* wild type strain was used as a negative control to ensure thiamphenicol selectivity in each passage. The mean and SD of three biological replicates is shown

Additional insight into the replicons’ replication behavior in *C. kluyveri* was obtained by determining the plasmid copy number using qPCR. Copy numbers were calculated based on the Ct values obtained from qPCR targeting *gyrA1* on the *C. kluyveri* chromosome and *catP* on the plasmids (Table 4). Among the tested plasmids, we observed the highest copy number for pMTL89151 with more than 300 plasmid copies per chromosome. The other plasmids all showed low copy numbers with less than ten plasmid copies per chromosome.

**Table 4.**
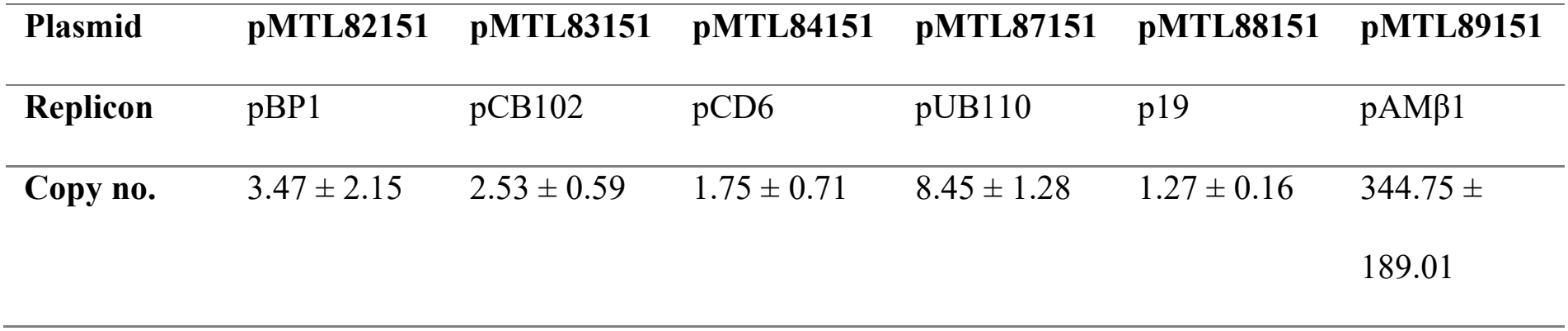
Plasmid copy number of pMTL82151, pMTL83151, pMTL84151, pMTL87151, pMTL88151 and pMTL89151 in *C. kluyveri* calculated from qPCR Ct values. Numbers given are relative to the single chromosome and presented as mean ± SD. Measurement was conducted in biological and technical triplicates or more replicates

The vectors used for 5-FC based counterselection and Cas9-based editing both comprise genes whose expression levels need to be balanced individually by the associated promoters. To assess promoter activity in *C. kluyveri*, we established a fluorescence reporter assay using the FAST reporter system. Heterologous promoters were integrated upstream of FAST between *NotI* and *NdeI* restriction sites and the resulting plasmids were used to quantify relative expression strength spectrophotometrically. A subset of the plasmids had been described previously (Schöllkopf et al. 2025), while two additional plasmids carrying the *adhE2* and *thl* promoters from *C. acetobutylicum* were constructed in this study. The plasmid pMTL83155 served as control. Fluorescence measurement was performed during mid-exponential phase using the ^TF^Coral fluorogen, and activity was evaluated as fold change relative to the vector control. Across the tested constructs, promoters showed numerical increases relative to the control. However, given the limited number of biological replicates (*n* = 3), none of the observed differences reached statistical significance after correction for multiple testing.

The *fdx* promoter from *C. sporogenes* (*CLSPOx_RS00425*) exhibited high activity with a 27-fold increase of fluorescence. Moderate activities were observed for the *araE* and *thl* promoters from *C. acetobutylicum* (*CA_RS07050*, *CA_RS14790)*, showing a fivefold increase. Finally, the *upp* promoter from *C. ljungdahlii* (*CLJU_c02320*), *adhE2* promoter from *C. acetobutylicum* (*CA_RS19390*) and the *fdx* promoter from *C. saccharobutylicum* (*CLSA_RS00830*) showed low activity, reaching a maximum of twofold increased fluorescence compared to the vector control (Fig. 3a).

**Fig. 3.**
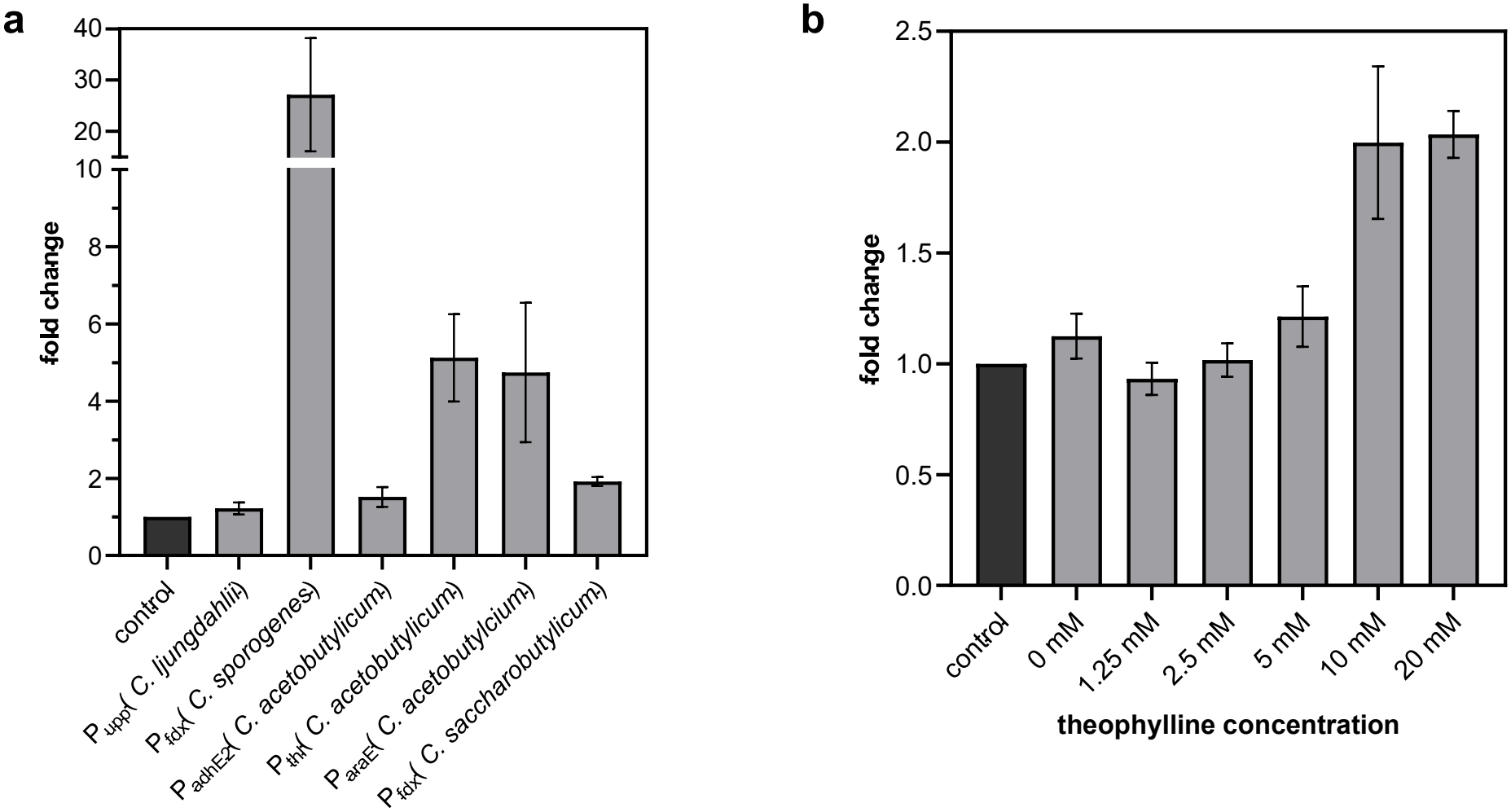
Promoter characterization based on fluorescence measurements of *C. kluyveri* carrying pMTL83155 with promoter-FAST fusions. Promoter activities were quantified by fluorescence normalized to OD_600_ using the FAST reporter with the fluorogen ^TF^Coral. The results are given in fold change relative to the vector control *C. kluyveri* pMTL83155. Measurements were performed in technical and biological triplicates, and data are shown as mean and SEM. **a** Characterization of heterologous promoters in *C. kluyveri* carrying pMTL83155 with promoter FAST fusions. **b** Characterization of the theophylline-dependent RS construct (Schöllkopf et al. 2025) in *C. kluyveri* carrying pMTL83155_RS. Activity was quantified at different theophylline concentrations from 0 to 20 mM

In a next step, we evaluated the induction of the riboswitch (RS) construct previously described (Schöllkopf et al. 2025) which comprises the theophylline-dependent translational riboswitch E* and the P_fdx_Rb promoter (Topp et al. 2010; Cañadas et al. 2019) by performing the FAST assay at increasing theophylline concentrations (0 – 20 mM). While only basal fluorescence activity was detected at theophylline concentrations of up to 5 mM, a twofold increase of fluorescence was observed at 10 mM and 20 mM theophylline, indicating an on/off effect of the RS construct in *C. kluyveri* DSM 555 (Fig. 3b). Due to the limited number of replicates, these differences did not reach statistical significance, after correction for multiple testing. Nevertheless, the observed increase in fluorescence is consistent with the previously described theophylline-dependent regulation of the RS construct (Schöllkopf et al. 2025).

### Establishment of two genome-editing systems for *C. kluyveri* to construct restriction-deficient strains

From the experiments described above, we selected appropriate regulatory elements for the construction of knockout vectors. Next, we established protocols to execute markerless genome-editing in *C. kluyveri* using 5-FC and Cas9-based counterselection. The most promising targets for first deletion attempts are the RM systems. Their deletion improved conjugation and transformation efficiencies of plasmids without *in vivo* methylation in other clostridia (Schöllkopf et al. 2025; Almeida et al. 2025; Huang et al. 2018). Therefore, we selected three endonucleases of different RM systems as targets for markerless gene knockouts via ACE. The first target was *ckl_2596* of the only identified type I RM system, the second was *ckl_2670*, which is associated with the dominant type II RM system, and the third was *ckl_3240* of the only identified type III RM system.

*C. kluyveri* wild type strain proved suitable for use with the 5-FC system, as it exhibited high tolerance against 5-FC (≤ 500 µg mL^-1^) and sensitivity to 5-fluorouracil (5-FU) at 30 µg mL^-1^, as previously described by Schneider (2024). Counterselection based on 5-FC also requires a replicon of low stability which makes *ori* pCD6 suitable for an application in so called ‘pseudo-suicide’ vectors (Minton et al. 2016). Combined with the cytosine deaminase CodA and the cytosine permease CodB from *C. ljungdahlii* this makes an efficient genome-editing system (Kostner et al. 2013; Huang et al. 2018). We put *codA* and *codB* under control of the *upp* promoter to allow modest expression of the counterselection genes and to minimize toxic side effects. The corresponding replicative deletion vectors, pAA12_Δ2596 and pAA12_Δ2670, were constructed carrying homologous flanking regions (750 – 1250 bp) which target the restriction enzyme genes *ckl_2596* and *ckl_2670*, respectively (Fig. 4a, Fig. 4b). The plasmids were successfully introduced into *C. kluyveri* via *in vivo* methylation based triparental conjugation, using thiamphenicol selection for initial transconjugant recovery.

**Fig. 4.**
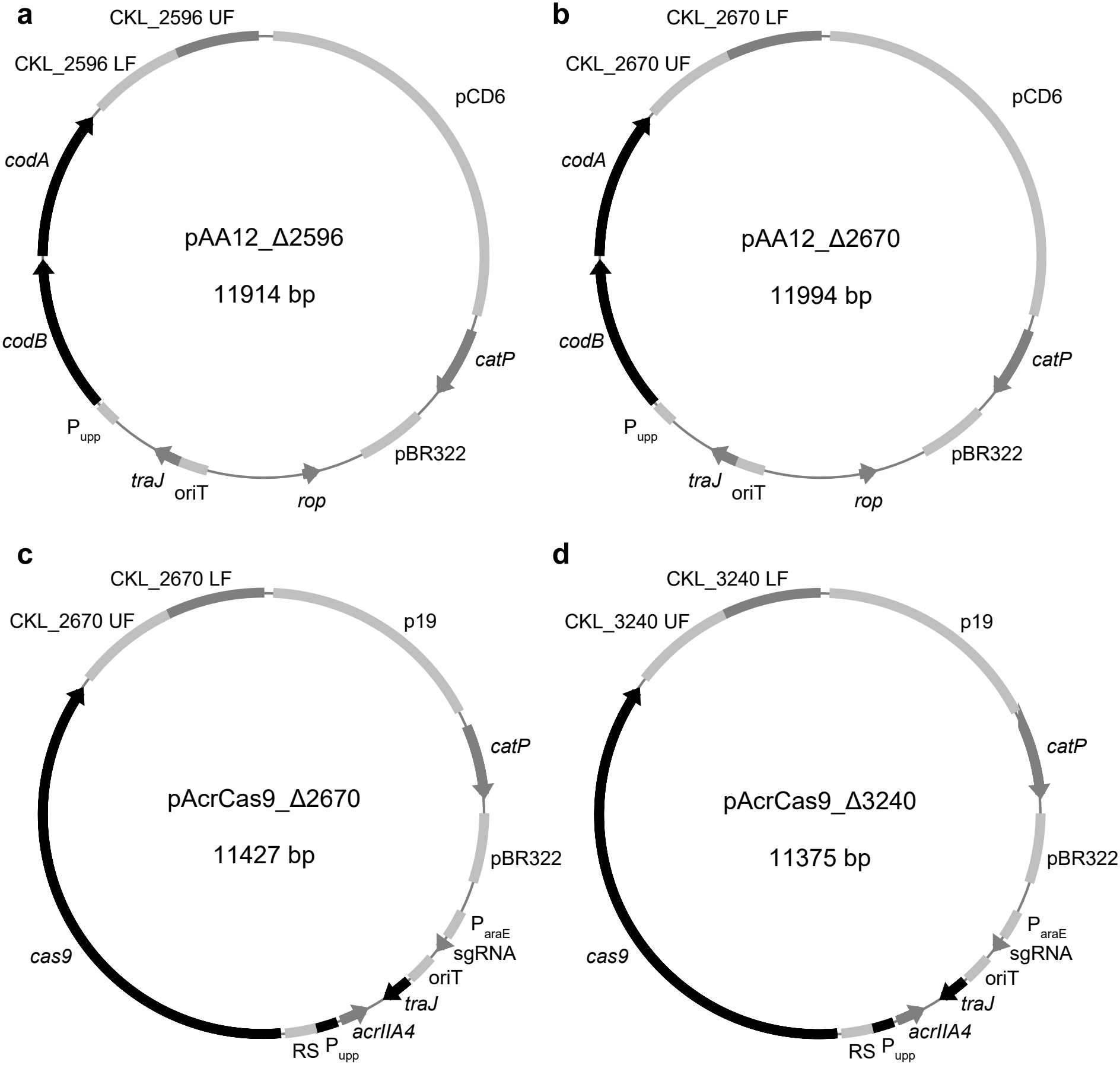
Plasmid maps of the 5-FC-based and Cas9-based deletion vectors used for genome-editing in *C. kluyveri*. The vectors carry a Gram-positive replicon, a *catP* antibiotic resistance cassette, a Gram-negative pBR322 replicon, and oriT and *traJ* to facilitate conjugative transfer. The respective target gene flanking regions are indicated. The Cas9-based deletion vectors are based on pAcrCas9 (Schöllkopf et al. 2025). **a** pAA12_Δ2596 carrying *codB* and *codA* controlled by P_upp_ and the flanking regions of *ckl_2596*. The Gram-negative replicon is regulated by *rop*. **b** pAA12_Δ2670 carrying *codB* and *codA* controlled by P_upp_ and the flanking regions of *ckl_2670*. The Gram-negative replicon is regulated by *rop*. **c** pAcrCas9_Δ2670 carrying sgRNA controlled by P_araE_, *acrIIA4* controlled by P_upp_, *cas9* controlled by RS, and the flanking regions of *ckl_2670*. **d** pAcrCas9_Δ3240 carrying sgRNA controlled by P_araE_, *acrIIA4* controlled by P_upp_, *cas9* controlled by RS, and the flanking regions of *ckl_3240*

The minimal inhibitory concentration (MIC) of 5-FC was determined in liquid culture using the reused pAA12_ ΔRMII construct, which was originally designed for deletion of the endonuclease CKL_2670 together with the methyltransferase CKL_2671 from the type II RM system. The vector backbone is identical to the subsequently used endonuclease deletion vectors, with only the respective flanking regions being exchanged, and was therefore used as a representative construct to establish the 5-FC counterselection conditions.

Since no detectable growth was observed at concentrations of ≥100 µg mL^-1^, counterselection was tested using 100 µg mL^-1^ of 5-FC. When applied directly after successful conjugation of pAA12_Δ2596 or pAA12_Δ2670, screening resulted only in *C. kluyveri* wild type alleles, indicating homology-directed repair happened only to an insufficient degree. To facilitate ACE, strains were successively cultivated under alternating antibiotic selection and selection-free conditions. This procedure selects for cells that underwent the first homologous recombination, since chromosomal integration assures stable transfer of the antibiotic resistance marker to both daughter cells, whereas non-integrated pseudo-suicide plasmids are progressively lost under selection-free cultivation, as demonstrated in the segregational stability assay. The progression of ACE can be monitored via PCR amplification of the target region and was documented for the *ckl_2670* knockout by agarose gel electrophoresis (Fig. 5a). In the first and second passages, only the wild type allele (5 kbp) was detected. The third passage showed a faint band specific for the deletion genotype (3.8 kbp) which became clearly visible in passage four. These results indicate that ACE, including two homologous recombination events, was successful and led to an enrichment of the deletion allele.

**Fig. 5.**
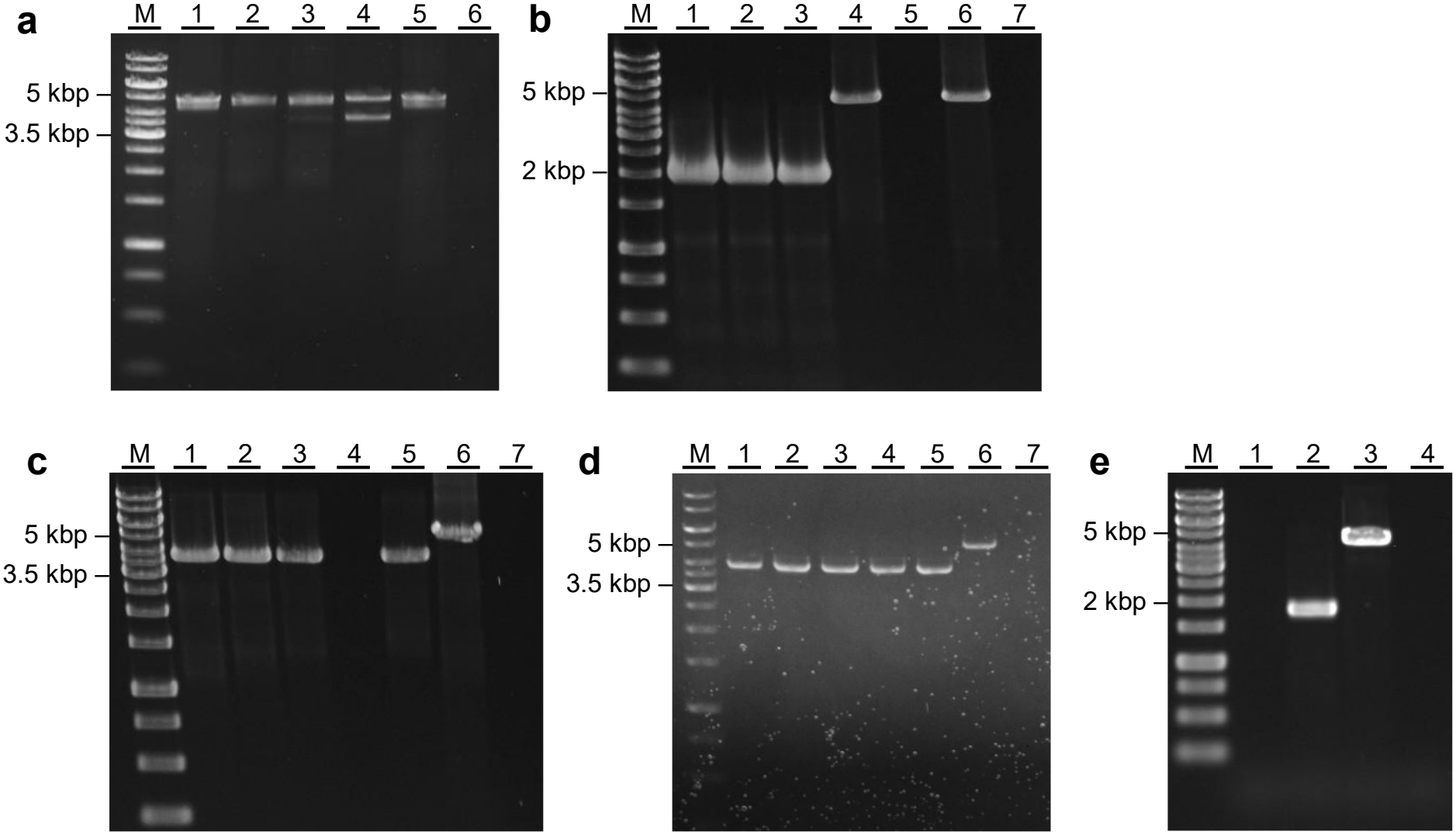
Genotype analysis of *C. kluyveri* via check-PCR and agarose gel electrophoresis. Check-PCR was performed on gDNA samples using the indicated primer pairs to distinguish wild type and deletion alleles. Evaluation was performed via gel electrophoresis (120 V, 30 min, 0.8% agarose (w/v)). **a** Genotype analysis of *C. kluyveri* over four successive cultivations with alternating antibiotic selection and selection-free treatment. Check-PCR over the target region of *ckl_2670* was performed using ORF2671_Check_fw/rv primers. The wild type allele yields a 5055 bp fragment, whereas the deletion allele yields a 3852 bp fragment. The deletion band enriches over the course of four successive cultivations. Lanes: (1-4) successive *C. kluyveri* cultures; (5) *C. kluyveri* WT; (6) water. **b** Genotype analysis of *C. kluyveri* after successful counterselection using the CKL2596_Check_fw/rv primers to confirm deletion of *ckl_2596* (2034 bp) or wild type (5063 bp). Lanes: (1-5) potential *C. kluyveri* knockout strains; (6) *C. kluyveri* WT; (7) water. **c** Genotype analysis of *C. kluyveri* after successful counterselection using the ORF2671_Check_fw/rv primers to confirm deletion of *ckl_2670* (3852 bp) or wild type (5055 bp). Lanes: (1-5) potential *C. kluyveri* knockout strains; (6) *C. kluyveri* WT; (7) water. **d** Genotype analysis of *C. kluyveri* after Cas9 induction of plasmid pAcrCas9_Δ2670. Check-PCR was performed using the ORF2671_Check_fw/rv primers to confirm deletion of *ckl_2670* (3852 bp) or wild type (5055 bp). Lanes: (1-5) potential *C. kluyveri* knockout strains; (6) *C. kluyveri* WT; (7) water. **e** Genotype analysis of *C. kluyveri* after Cas9 induction of plasmid pAcrCas9_Δ3240. Check-PCR was performed using the CKL3240_Check_fw/rev primers to confirm deletion of *ckl_3240* (1869 bp) or wild type (4616 bp). Lanes: (1-2) potential *C. kluyveri* knockout strains; (3) *C. kluyveri* WT; (4) water

Following successive cultivation, counterselection of the mixed-genotype cultures resulted in colonies showing single deletion bands and complete plasmid loss. In this way, the endonucleases CKL_2596 of the type I RM system and CKL_2670 of the type II RM system were successfully deleted using the 5-FC based counterselection system (Fig. 5b, Fig. 5c). All 43 initially screened colonies from the *ckl_2596* and *ckl_2670* knockout approaches were sensitive to thiamphenicol. Deletions were confirmed by sequencing, plasmid loss was confirmed by absence of PCR product targeting the flanking regions on the plasmid and absence of growth in TM4040 medium supplemented with 10 µg mL^-1^ thiamphenicol. An inducible, highly efficient Cas9-based genome-editing system was reported recently for *Clostridium cellulovorans* (Schöllkopf et al. 2025). The vector pAcrCas9 presented there contains the Gram-positive replicon p19 (Schöllkopf et al. 2025) which demonstrated high segregational stability and a low plasmid copy number in *C. kluyveri*. These characteristics were intended to support maintenance of the *cas9*-carrying plasmid during cell division, and to reduce off-target effects. The editing vector encodes *cas9* controlled by the RS construct, the single-guide RNA (sgRNA) is expressed from an *araE* promoter, and the anti-CRISPR protein AcrIIA4 is under the control of an *upp* promoter (Schöllkopf et al. 2025).

The promoter expression levels reported in *C. cellulovorans* (Schöllkopf et al. 2025) were comparable to those we observed in *C. kluyveri*, which indicates usability of the vector in *C. kluyveri*. Therefore, pAcrCas9 was used to construct deletion vectors, pAcrCas9_Δ2670 and pAcrCas9_Δ3240, targeting the type II restriction enzyme CKL_2670 and the type III restriction enzyme CKL_3240, respectively. For each knockout, the sgRNA was adjusted to include a target-specific seed sequence, and homologous flanking regions (750 – 1250 bp) of the target were introduced into the vector to enable homology-directed repair (Fig. 4c, Fig. 4d).

As *cas9* activity was controlled by the transcription regulation by the RS construct and binding of AcrIIA4, the editing vectors were constructed without difficulty in *E. coli* TOP10 and introduced in *C. kluyveri* using triparental conjugation and *in vivo* methylation. In positive transconjugant clones Cas9 was induced by plating on medium supplemented with 10 mM theophylline and 10 µg mL^-1^ thiamphenicol. Under these conditions, only cells with the desired mutation were expected to survive, as the wild type allele would be targeted for cleavage by the active Cas9 enzyme. After confirming the knockout, plasmid curing was performed by re-streaking the colonies on plates without antibiotics. Thiamphenicol sensitive clones were verified by PCR and sequencing for the correct genotype and by absence of PCR product and thiamphenicol sensitivity for plasmid loss. For the knockouts of *ckl_2670* and *ckl_3240*, 5 of 120 and 2 of 60 initially screened colonies, respectively, were sensitive to thiamphenicol. Using this method, we successfully deleted the restriction enzyme of the type II RM system (*ckl_2670*) and of the type III RM system (*ckl_3240*) (Fig. 5d, Fig. 5e).

### Phenotype analysis of restriction-deficient *C. kluyveri* strains

Three restriction-deficient strains of *C. kluyveri* were constructed to enhance the genetic accessibility for using ACE. To examine the effect of each knockout, conjugation efficiencies were assessed for the strains *C. kluyveri Δckl_2596*, *C. kluyveri Δckl_2670*, and *C. kluyveri Δckl_3240* using the plasmid pMTL82151 with and without prior *in vivo* methylation in the *E. coli* donor strain. Putative transconjugants were randomly selected to verify plasmid presence and recipient genotype by PCR.

In three biological replicates, no transconjugants were detected when wild type, type I RM knockout, or type III RM knockout strains were used as recipients. On the contrary, using the type II RM knockout strain as recipient yielded 1.43 x 10^5^ CFU mL^-1^ transconjugants. In relation to the number of viable recipient cells, this corresponds to a conjugation efficiency of 2.66 %, yielding approximately 40,000 transconjugants per experiment as described here (Table 5).

**Table 5.** Evaluation of conjugation efficiencies of *C. kluyveri* strains with and without prior *in vivo* methylation. The efficiencies were determined as percentage of transconjugants per viable recipient cell in biological triplicates. Plates were only considered with a colony count from 15 – 300 as suggested by the U.S. Food and Drug Administration (2025). ND, not detected; ND indicates that no transconjugants were detected

| Strain | Donor | Transconjugants [CFU/ml] | Recipients [CFU/ml] | Efficiency |
|---|---|---|---|---|
| *C. kluyveri* DSM 555 | Unmethylated | ND | 6.87 ± 2.89 x 10<sup>6</sup> | ND |
| *C. kluyveri* Δ*ckl_2596* | Unmethylated | ND | 8.15 ± 2.44 x 10<sup>6</sup> | ND |
| *C. kluyveri* Δ*ckl_2670* | Unmethylated | 1.43 ± 0.18 x 10<sup>5</sup> | 6.74 ± 3.4 x 10<sup>6</sup> | 2.66 ± 1.23 % |
| *C. kluyveri* Δ*ckl_3240* | Unmethylated | ND | 5.21 ± 3.57 x 10<sup>6</sup> | ND |
| *C. kluyveri* DSM 555 | Methylated | 5.62 ± 1.97 x 10<sup>4</sup> | 6.98 ± 2.96 x 10<sup>6</sup> | 0.98 ± 0.45 % |
| *C. kluyveri* Δ*ckl_2596* | Methylated | 9.72 ± 3.46 x 10<sup>3</sup> | 8.42 ± 2.65 x 10<sup>6</sup> | 0.13 ± 0.05 % |
| *C. kluyveri* Δ*ckl_2670* | Methylated | 8.23 ± 1.48 x 10<sup>4</sup> | 6.8 ± 3.37 x 10<sup>6</sup> | 1.47 ± 0.66 % |
| *C. kluyveri* Δ*ckl_3240* | Methylated | 6.63 ± 1.82 x 10<sup>4</sup> | 5.00 ± 1.48 x 10<sup>6</sup> | 1.40 ± 0.46 % |

To examine whether the additional RM system knockouts influence conjugation efficiency, the experiment was repeated using donor strains applying *in vivo* methylation from plasmid pCKL2671. Under these conditions, plasmid transfer was successful for all recipients (Table 5). Notably, the conjugation efficiency of *C. kluyveri Δckl_2670* decreased from 2.66 % without methylation to 1.47 % using methylated DNA, corresponding to a numerical decrease of approximately 45 %, although the difference was not statistically significant, due to a limited number of replicates (*n* = 3).

Among the experiments applying methylated DNA, the wild type strain showed a conjugation efficiency of 0.98 %, whereas the type II and type III RM knockout strains reached 1.47 % and 1.4 %, respectively, although these differences were not statistically significant. In contrast, pairwise comparisons revealed significant differences between the type I RM system knockout strain *C. kluyveri Δckl_2596*, reaching only 0.13 % conjugation efficiency, and strains *C. kluyveri Δckl_2670* and *C. kluyveri Δckl_3240* after Bonferroni correction, but the difference to the wild type strain did not reach statistical significance after correction (*p* = 0.013). Nevertheless, the deletion of *ckl_2596* was associated with a noticeable numerical reduction of conjugation efficiency to around 13 % relative to the wild type level.

## Discussion

Given the large biotechnological potential of chain-elongating bacteria like *C. kluyveri*, we established efficient genetic tools to allow metabolic engineering of this microorganism. These include a triparental conjugation protocol providing reliable genetic accessibility, a set of characterized heterologous promoters for controlled gene expression, and two complementary genome-editing systems. Using these tools, we constructed the first reported chromosomal modifications in the secondary fermenting microorganism *C. kluyveri*, resulting in a restriction-deficient strain with drastically improved conjugation efficiency.

Although conjugation can be a reliable method for DNA transfer into clostridia, restriction-modification (RM) systems often limit genetic accessibility of wild type strains (Roberts et al. 2003), resulting in low conjugation efficiencies or failure of DNA transfer (Williams et al. 1990; Yu et al. 2012; Schöllkopf et al. 2025; Des Purdy et al. 2002; Lesiak et al. 2014). According to REBASE, *C. kluyveri* DSM 555 encodes several putative RM systems (Roberts et al. 2023), suggesting similar constraints on DNA uptake.

This assumption was further emphasized by an *in vitro* restriction assay adapted from (Yang et al. 2016), in which *C. kluyveri* cell extract showed strong restriction activity against the plasmid pMTL82151. The assay also revealed that heterologous expression of methyltransferase *ckl_2671* provides effective protection against restriction, as no detectable restriction activity was observed. On the other hand, expression of *ckl_3239* and *ckl_2314* did not provide detectable protection against restriction from CFE. Schlaiß et al. (2026) reported similar findings supporting the role of CKL_2671-mediated methylation using an *in vitro* restriction assay, in which expression of *ckl_2671* reduced restriction against pMTL83151 using an inducible system. Furthermore, Schlaiß et al. (2026) and Agena et al. (2026) identified a <u>C</u>CGG methylation site associated with the CKL_2671 methyltransferase as the target site for restriction.

Previous reports demonstrated that *in vivo* methylation in an *E. coli* host strain expressing cognate methyltransferases of RM systems substantially improved or enabled conjugative DNA transfer in other clostridia (Schöllkopf et al. 2025; Lesiak et al. 2014; Des Purdy et al. 2002). Accordingly, implementation of *in vivo* methylation from *ckl_2671* in a triparental conjugation protocol allowed us to overcome the restriction barrier in *C. kluyveri* and provided reliable genetic accessibility, as previously described by Schneider 2024. These results are consistent with and corroborate the independently conducted studies published by Schlaiß et al. (2026) and Agena et al. (2026). Both studies used different conjugation helper strains and donor-plasmids but demonstrated successful plasmid transfer using *in vivo* methylation approaches in a triparental and biparental conjugation protocol, respectively (Schlaiß et al. 2026; Agena et al. 2026).

While effective, these approaches require additional preparatory steps and additional antibiotic selection for the methylation plasmid. As demonstrated in other clostridia, construction of restriction-deficient strains eliminates these requirements and can further improve conjugation efficiency (Huang et al. 2018; Almeida et al. 2025). Consequently, *in vivo* methylation served as an initial workaround enabling the establishment of markerless genome-editing systems and the targeted knockout of RM-associated endonucleases to obtain an improved restriction-deficient *C. kluyveri* strain that can serve as the basis for future metabolic engineering of this microorganism.

Genomic engineering based on counterselection often involves the use of suicide vectors to select for plasmid integration via homologous recombination. Lacking the ability to replicate in the host, only cells that underwent a first recombination event successfully retain and propagate the antibiotic resistance marker. In contrast, replicative plasmids can be introduced more easily, as no chromosomal integration is required, but ACE can be achieved only when a replication-defective (pseudo-suicide) replicon is used (Minton et al. 2016).

Cas9-based genome-editing profits from recombination induced by the targeted double-strand break (Nishimasu et al. 2014) rather than recombination due to spontaneous strand breaks. This ensures a more reliable ACE after induction of the *cas9* gene.

Beyond segregational stability, plasmid copy number is an important parameter in such genome-editing systems, as high copy numbers may lead to detrimental gene doses. Although plasmid copy number is closely interrelated with the replicon, both are influenced by multiple factors, such as replication mechanism, plasmid structure and the host strain (Ilhan et al. 2019; Lee et al. 2006; Schmidt et al. 1996; Kramer 2016; Minton et al. 2016). These multifactorial relations were also considered in our system, when we had to choose from low copy number plasmids with either high or low segregational stability. The replicons p19 (pMTL88151) and pCD6 (pMTL84151) exhibited the lowest (1.27 copies per chromosome) and second lowest (1.75 copies per chromosome) copy number, respectively, but differed markedly in stability. While p19 has a high stability with 92 % of colonies retaining thiamphenicol resistance after five selection-free passages, pCD6 was highly unstable with less than 1 % of colonies retaining thiamphenicol resistance after the first selection-free passage. These characteristics render p19 suitable for Cas9-based genome-editing and pCD6 suitable for 5-FC based counterselection. Low copy numbers ranging from 1-10 plasmids per chromosome were also observed for pBP1 (pMTL82151), pCB102 (pMTL83151), and pUB110 (pMTL87151), but all of them showed a high segregational stability. In contrast, pAMβ1 (pMTL89151) exhibited a high copy number with medium stability. Overall, plasmid copy number did not appear to be directly related to segregational stability, further emphasizing the multifactorial nature of plasmid copy number regulation.

For appropriate regulation of gene expression in both genome-editing systems, heterologous promoters were characterized using a FAST reporter assay. The applicability of FAST as a reporter system in *C. kluyveri* has independently been demonstrated by Agena et al. (2026). The authors confirmed plasmid-based expression by fluorescence measurements of FAST expressed under the control of the *fdx* promoter from *C. sporogenes* using 4-hydroxy-3-methylbenzylidene-rhodanine (HMBR) as fluorogen. Agena et al. (2026) also demonstrated functional expression of a Flavin-Binding Fluorescent Protein (FbFP) in *C. kluyveri*, further establishing fluorescence-based reporter systems for this organism. In this study, we established a FAST reporter assay to characterize the activity of different heterologous promoters in *C. kluyveri* using ^TF^Coral as an alternative fluorogen. Inducible expression of *cas9* was achieved using a RS construct comprising the P_fdx_Rb promoter and the theophylline-dependent translational riboswitch E* (Topp et al. 2010; Cañadas et al. 2019; Schöllkopf et al. 2025) that numerically showed a regulation of translation at 10 mM theophylline in the FAST reporter assay. The *araE* promoter from *C. acetobutylicum* exhibited moderate activity, sufficient to maintain expression of the single guide RNA and the *upp* promoter from *C. ljungdahlii* proved particularly suitable for the regulation of the anti-CRISPR protein AcrIIA4. Moderate expression in *E. coli* (Schöllkopf et al. 2025) and low expression in *C. kluyveri* (according to our data) were intended to limit off-target effects of Cas9 in *E. coli* without compromising Cas9 activity in *C. kluyveri*. In contrast to the RiboCas system described by Cañadas et al. (2019), which relies on riboswitch-mediated regulation of *cas9* expression, the system developed here combines riboswitch-based regulation with an additional layer of Cas9 inhibition at the protein level through AcrIIA4. This design was intended to provide additional control over Cas9 activity and to mitigate potential basal Cas9 activity associated with riboswitch leakiness.

The *upp* promoter also proved advantageous for the 5-FC counterselection, in which low expression of the counterselection genes *codA* and *codB* allowed efficient counterselection by adjusting the 5-FC concentration to 100 µg mL^-1^.

Based on these data, we selected appropriate regulatory elements and successfully established two genome-editing systems for *C. kluyveri* DSM 555, allowing to construct the first chromosomal modifications in this microorganism. Endonucleases of three RM systems were selected as knockout targets to improve genetic accessibility and eliminate the need for *in vivo* methylation during DNA transfer. Gene-knockouts of endonucleases CKL_2596 and CKL_3240 were achieved using 5-FC-based and Cas9-based editing, respectively, while endonuclease *ckl_2670* was successfully deleted using each system.

Both genome-editing systems had their advantages and limitations in use. The 5-FC-based genome-editing relies on homology-directed repair at naturally occurring strand breaks, resulting in lower recombination frequencies (Kowalczykowski 2000; Doudna and Charpentier 2014). This often requires successive cultivations to enrich the desired knockout alleles, consistent with our observation that none of the chromosomal deletion mutants generated in this study displayed the desired deletion allele directly after successful conjugation. The deletion allele became detectable by check-PCR only after successive cultivation. This procedure may be more difficult for mutations that impose a severe growth disadvantage on *C. kluyveri*, as those clones can be overgrown by the wild type. While the 5-FC-based genome-editing provides easier plasmid construction without additional expression of a sgRNA and does not require nearby PAM sequences, it also facilitates plasmid curing. After 5-FC counterselection, all 43 clones screened during the generation of the Δ*ckl_2596* and Δ*ckl_2670* mutants were sensitive to thiamphenicol, indicating plasmid loss and no 5-FC-resistant escape mutants were observed. Consistent with this, plasmid-specific PCR did not yield the expected plasmid-specific fragment in the tested thiamphenicol-sensitive clones. However, 5-FC counterselection does not directly select for the desired chromosomal genotype. Therefore, additional screening is required to distinguish deletion mutants from wild type clones, consistent with observations reported in *C. cellulovorans* (Almeida et al. 2025).

In contrast, the Cas9-based system enabled efficient genome editing by inducing the required homology repair for ACE by targeted DNA cleavage (Doudna and Charpentier 2014). Following Cas9 induction, the desired chromosomal deletion could be detected, while the wild type genotype was no longer observed. This also allows for the construction of mutations that reduce viability more severely, as Cas9 induced double strand breaks directly counter-select the wild type allele. However, though the high stability of the p19 replicon ensures efficient transconjugation of the pAcrCas9 plasmids, plasmid curing required more extensive screening because no plasmid counterselection mechanism is incorporated into the Cas9 plasmid. Instead, plasmid curing relied on spontaneous plasmid loss, with only 5 of 120 and 2 of 60 initially screened colonies showing sensitivity to thiamphenicol for the Δ*ckl_2670* and Δ*ckl_3240* strains, respectively. Similar observations were reported for *C. cellulovorans* (Schöllkopf et al. 2025).

### Conjugation efficiency

As discussed above, the importance of *in vivo* methylation for DNA transfer into clostridia has been well documented. Accordingly, conjugation without prior *in vivo* methylation was not possible for wild type strains *C. saccharobutylicum* NCP 262 and *Clostridioides difficile* CD6 (Lesiak et al. 2014; Des Purdy et al. 2002). Only low conjugation efficiencies have been reported for *C. acetobutylicum* NCIB 8052, *C. tyrobutyricum* ATCC 25755 or *C. cellulovorans* 743B, reaching efficiencies of 4.7 x 10^-5^, 3.32 x 10^-6^, and 2.47 x 10^-8^, respectively (Williams et al. 1990; Yu et al. 2012; Schöllkopf et al. 2025). Applying *in vivo* methylation, however, improved conjugation efficiency for *C. cellulovorans* 743B to 1.48 x 10^-7^ (Schöllkopf et al. 2025) and enabled successful DNA transfer into *C. saccharobutylicum* NCP262, reaching 1.7 x 10^-3^ transconjugants per recipient (Lesiak et al. 2014), as well as into *Cs. difficile* CD6 reaching a conjugation frequency of 2.0 x 10^-6^ transconjugants per donor (Des Purdy et al. 2002).

Beyond *in vivo* methylation, targeted knockouts of RM systems have been reported to further increase the conjugation efficiency while simultaneously reducing preparatory effort by eliminating the need for methylation. Restriction-deficient *C. saccharobutylicum* and *C. cellulovorans* reached conjugation efficiencies of 3.7 x 10^-3^ and 3.67 x 10^-5^ transconjugants per recipient, respectively, without prior RM-specific *in vivo* methylation (Huang et al. 2018; Almeida et al. 2025).

Similar observations were made for *C. kluyveri* DSM 555. Initial conjugation attempts were unsuccessful, but *in vivo* methylation using plasmid pCKL_2671 allowed reliable triparental conjugation with an efficiency of 9.8 x 10^-3^ transconjugants per recipient. These findings are consistent with the independent study by Schlaiß et al. (2026), who demonstrated that unmethylated DNA is susceptible to restriction by *C. kluyveri* cell extracts and subsequently achieved plasmid transfer by conjugation using *in vivo* methylation from CKL_2671. Similarly, Agena et al. (2026) demonstrated the importance of CKL_2671-mediated methylation for plasmid transfer, as conjugation was not possible using unmethylated DNA, but reported transfer values for methylated plasmids ranged from 3 x 10^-2^ to 4.2 x 10^-1^ transconjugants per recipient. Notably, Agena et al. (2026) used a biparental conjugation system, in which methylation and conjugative transfer were combined in a single donor strain. Compared to the triparental conjugation protocol used here, this difference may contribute to differences in transfer efficiency.

In addition to optimizing the conjugation system, we investigated whether the restriction barrier itself could be further reduced. Genomic deletion of the type II RM system endonuclease CKL_2670 numerically increased conjugation efficiency to 2.66 x 10^-2^ transconjugants per recipient without the need for RM-specific *in vivo* methylation in the *E. coli* donor strain used.

In contrast, knocking out the endonucleases CKL_2596 (type I RM system) and CKL_3240 (type III RM system) did not facilitate conjugation without *in vivo* methylation. When using methylated donor DNA, plasmid transfer was successful for all recipient strains (Table 5). The type II RM system knockout strain was the only strain for which conjugation efficiency could be directly compared with and without *in vivo* methylation. Here, a numerical decrease of approximately 45 % was observed when using methylated donor DNA. However, due to the limited number of replicates (*n* = 3) this difference did not reach statistical significance. A possible explanation is an additional burden associated with maintenance of the methylation-plasmid and the corresponding antibiotic selection.

Among the strains tested with methylated DNA, *C. kluyveri* wild type, *C. kluyveri Δckl_2670* and *C. kluyveri Δckl_3240*, showed no statistically detectable differences in conjugation efficiency under the conditions tested. In contrast, deletion of *ckl_2596* in the type I RM system resulted in a significant reduction in conjugation efficiency compared with *C. kluyveri Δckl_2670* and *C. kluyveri Δckl_3240*, but the difference between *C. kluyveri Δckl_2596* and the wild type strain did not reach the Bonferroni corrected significance threshold. These results indicate a potential strain-specific effect of the *ckl_2596* deletion on DNA transfer; however, the underlying cause remains unclear.

Overall, determination of conjugation efficiencies in restriction-deficient *C. kluyveri* strains confirmed the dominant role of the type II RM system, consistent with the initial results from the CFE restriction assay. The corresponding knockout mutant *C. kluyveri Δckl_2670* represents a strain with highly improved and persistent genetic accessibility without the need for prior methylation steps.

*C. kluyveri*, which performs chain elongation via reverse β-oxidation, is an interesting microorganism for industrial fermentation processes. In co-cultures with gas-fermenting acetogens, synthesis gas derived from municipal waste gasification or steel industry off-gases can be converted to medium-chain alcohols such as *n*-butanol and *n*-hexanol. In this context, a synthetic co-culture of *C. carboxidivorans* and *C. kluyveri* has been established in stirred tank bioreactors with continuous gassing and shown to outperform the corresponding monocultures (Bäumler et al. 2022; Bäumler et al. 2023). However, different growth optima of the co-culture partners still limit overall process performance and product formation. But the efficient genetic tools for markerless genome-editing established for *C. kluyveri* in this study now enable targeted strain optimization. Especially the restriction-deficient strain *C. kluyveri Δckl_2670* allows efficient genetic work based on reliable DNA transfer without cumbersome prior *in vivo* methylation using two plasmid systems. Combined with the two efficient genome-editing systems, this provides a robust platform for future metabolic engineering of *C. kluyveri*.

## Supporting information

ESM, full uncropped gels

## Statements and Declarations

### Author contribution

AA, AE, WL and DW conceived the study; WL, AE and DW acquired funding; AA, SB and MS performed the experimental work with strategic input by AS and VB. AA drafted the manuscript with contributions from WL and AE. All authors read and approved the final manuscript.

## Acknowledgements and Funding

We thank Lina Adams, Lena Glanz, Jonas Habdank, Carolin Raab, Golsa Naghian and Isabella Ciampi for the technical support. We further thank Holger Edelmann and Luciana Almeida for many valuable discussions and helpful advice.

## Ethics approval

This article does not contain any studies involving human participants or animals performed by any of the authors.

## Data availability

The vector maps and the datasets generated during this study are available from the corresponding author upon reasonable request. The *C. kluyveri* strains generated in this study are also available from the corresponding author upon request.

## References

Agena EM, Badani AA, Lindner BG, Gois IM, Dempster AW, Minton NP, Mahadevan R, Lawson CE (2026) Enabling Plasmid-Based Expression in *Clostridium kluyveri* Using a Biparental Methylation-Conjugation System. ACS Synth Biol 15:1689–1698. doi: 10.1021/acssynbio.5c00788

Almeida L, Schöllkopf A, Edelmann H, Ehrenreich A, Liebl W (2025) Markerless deletion of the putative type I and III restriction-modification systems in the cellulolytic bacterium *Clostridium cellulovorans* using a *codBA*-based counterselection technique. Journal of Biotechnology 397:22–31. doi: 10.1016/j.jbiotec.2024.11.001

Barker HA (1937) The production of caproic and butyric acids by the methane fermentation of ethyl alcohol. Arch. Microbiol. 8:415–421. doi: 10.1007/BF00407210

Bäumler M, Burgmaier V, Herrmann F, Mentges J, Schneider M, Ehrenreich A, Liebl W, Weuster-Botz D (2023) Continuous Production of Ethanol, 1-Butanol and 1-Hexanol from CO with a Synthetic Co-Culture of *Clostridia* Applying a Cascade of Stirred-Tank Bioreactors. Microorganisms 11. doi: 10.3390/microorganisms11041003

Bäumler M, Schneider M, Ehrenreich A, Liebl W, Weuster-Botz D (2022) Synthetic co-culture of autotrophic *Clostridium carboxidivorans* and chain elongating *Clostridium kluyveri* monitored by flow cytometry. Microb Biotechnol 15:1471–1485. doi: 10.1111/1751-7915.13941

Blin K, Shaw S, Tong Y, Weber T (2020) Designing sgRNAs for CRISPR-BEST base editing applications with CRISPy-web 2.0. Synth Syst Biotechnol 5:99–102. doi: 10.1016/j.synbio.2020.05.005

Cañadas IC, Groothuis D, Zygouropoulou M, Rodrigues R, Minton NP (2019) RiboCas: A Universal CRISPR-Based Editing Tool for *Clostridium*. ACS Synth Biol 8:1379–1390. doi: 10.1021/acssynbio.9b00075

Cui Y, Yang K-L, Zhou K (2021) Using Co-Culture to Functionalize *Clostridium* Fermentation. Trends in Biotechnology 39:914–926. doi: 10.1016/j.tibtech.2020.11.016

Des Purdy, O’Keeffe TAT, Elmore M, Herbert M, McLeod A, Bokori-Brown M, Ostrowski A, Minton NP (2002) Conjugative transfer of clostridial shuttle vectors from *Escherichia coli* to *Clostridium difficile* through circumvention of the restriction barrier. Molecular Microbiology 46:439–452. doi: 10.1046/j.1365-2958.2002.03134.x

Doudna JA, Charpentier E (2014) Genome editing. The new frontier of genome engineering with CRISPR-Cas9. Science 346:1258096. doi: 10.1126/science.1258096

García V, Päkkilä J, Ojamo H, Muurinen E, Keiski RL (2011) Challenges in biobutanol production: How to improve the efficiency? Renewable and Sustainable Energy Reviews 15:964–980. doi: 10.1016/j.rser.2010.11.008

Heap JT, Pennington OJ, Cartman ST, Minton NP (2009) A modular system for *Clostridium* shuttle plasmids. J Microbiol Methods 78:79–85. doi: 10.1016/j.mimet.2009.05.004

Henstra AM, Sipma J, Rinzema A, Stams AJM (2007) Microbiology of synthesis gas fermentation for biofuel production. Curr Opin Biotechnol 18:200–206. doi: 10.1016/j.copbio.2007.03.008

Huang C-N, Liebl W, Ehrenreich A (2018) Restriction-deficient mutants and marker-less genomic modification for metabolic engineering of the solvent producer *Clostridium saccharobutylicum*. Biotechnol Biofuels 11:264. doi: 10.1186/s13068-018-1260-3

Huang H, Chai C, Li N, Rowe P, Minton NP, Yang S, Jiang W, Gu Y (2016) CRISPR/Cas9-Based Efficient Genome Editing in *Clostridium ljungdahlii*, an Autotrophic Gas-Fermenting Bacterium. ACS Synth Biol 5:1355–1361. doi: 10.1021/acssynbio.6b00044

Ilhan J, Kupczok A, Woehle C, Wein T, Hülter NF, Rosenstiel P, Landan G, Mizrahi I, Dagan T (2019) Segregational Drift and the Interplay between Plasmid Copy Number and Evolvability. Mol Biol Evol 36:472–486. doi: 10.1093/molbev/msy225

Kim JY, Yu HE, Kim MH, Lee SY (2026) Beyond petrochemicals: challenges and opportunities in industrial-scale biomanufacturing. Nat Commun 17:4819. doi: 10.1038/s41467-026-73835-1

Kostner D, Peters B, Mientus M, Liebl W, Ehrenreich A (2013) Importance of *codB* for new *codA*-based markerless gene deletion in *Gluconobacter* strains. Appl Microbiol Biotechnol 97:8341–8349. doi: 10.1007/s00253-013-5164-7

Kostner D, Rachinger M, Liebl W, Ehrenreich A (2017) Markerless deletion of putative alanine dehydrogenase genes in *Bacillus licheniformis* using a *codBA*-based counterselection technique. Microbiology (Reading) 163:1532–1539. doi: 10.1099/mic.0.000544

Kowalczykowski SC (2000) Initiation of genetic recombination and recombination-dependent replication. Trends in Biochemical Sciences 25:156–165. doi: 10.1016/S0968-0004(00)01569-3

Kramer MG (2016) Determination of Plasmid Segregational Stability in a Growing Bacterial Population. Methods Mol Biol 1409:125–133. doi: 10.1007/978-1-4939-3515-4_11

Lee C, Kim J, Shin SG, Hwang S (2006) Absolute and relative QPCR quantification of plasmid copy number in *Escherichia coli*. Journal of Biotechnology 123:273–280. doi: 10.1016/j.jbiotec.2005.11.014

Lesiak JM, Liebl W, Ehrenreich A (2014) Development of an *in vivo* methylation system for the solventogen *Clostridium saccharobutylicum* NCP 262 and analysis of two endonuclease mutants. Journal of Biotechnology 188:97–99. doi: 10.1016/j.jbiotec.2014.07.005

Liu W, Zuo H, Wang J, Xue Q, Ren B, Yang F (2021) The production and application of hydrogen in steel industry. International Journal of Hydrogen Energy 46:10548–10569. doi: 10.1016/j.ijhydene.2020.12.123

Mermelstein LD, Papoutsakis ET (1993) *In vivo* methylation in *Escherichia coli* by the *Bacillus subtilis* phage phi 3T I methyltransferase to protect plasmids from restriction upon transformation of *Clostridium acetobutylicum* ATCC 824. Appl Environ Microbiol 59:1077–1081. doi: 10.1128/aem.59.4.1077-1081.1993

Minton NP, Ehsaan M, Humphreys CM, Little GT, Baker J, Henstra AM, Liew F, Kelly ML, Sheng L, Schwarz K, Zhang Y (2016) A roadmap for gene system development in *Clostridium*. Anaerobe 41:104–112. doi: 10.1016/j.anaerobe.2016.05.011

Nishimasu H, Ran FA, Hsu PD, Konermann S, Shehata SI, Dohmae N, Ishitani R, Zhang F, Nureki O (2014) Crystal structure of Cas9 in complex with guide RNA and target DNA. Cell 156:935–949. doi: 10.1016/j.cell.2014.02.001

Plamont M-A, Billon-Denis E, Maurin S, Gauron C, Pimenta FM, Specht CG, Shi J, Quérard J, Pan B, Rossignol J, Moncoq K, Morellet N, Volovitch M, Lescop E, Chen Y, Triller A, Vriz S, Le Saux T, Jullien L, Gautier A (2016) Small fluorescence-activating and absorption-shifting tag for tunable protein imaging *in vivo*. Proc Natl Acad Sci U S A 113:497–502. doi: 10.1073/pnas.1513094113

Raleigh EA, Brooks JE (1998) Restriction Modification Systems: Where They Are and What They Do. In: Bacterial Genomes. Springer, Boston, MA, pp 78–92

Roberts RJ, Belfort M, Bestor T, Bhagwat AS, Bickle TA, Bitinaite J, Blumenthal RM, Degtyarev SK, Dryden DTF, Dybvig K, Firman K, Gromova ES, Gumport RI, Halford SE, Hattman S, Heitman J, Hornby DP, Janulaitis A, Jeltsch A, Josephsen J, Kiss A, Klaenhammer TR, Kobayashi I, Kong H, Krüger DH, Lacks S, Marinus MG, Miyahara M, Morgan RD, Murray NE, Nagaraja V, Piekarowicz A, Pingoud A, Raleigh E, Rao DN, Reich N, Repin VE, Selker EU, Shaw P-C, Stein DC, Stoddard BL, Szybalski W, Trautner TA, van Etten JL, Vitor JMB, Wilson GG, Xu S (2003) A nomenclature for restriction enzymes, DNA methyltransferases, homing endonucleases and their genes. Nucleic Acids Res 31:1805–1812. doi: 10.1093/nar/gkg274

Roberts RJ, Vincze T, Posfai J, Macelis D (2023) REBASE: a database for DNA restriction and modification: enzymes, genes and genomes. Nucleic Acids Res 51:D629–D630. doi: 10.1093/nar/gkac975

Schlaiß C, Baur ST, Marsh JW, Gemeinhardt K, Angenent LT (2026) Genetic modification of *Clostridium kluyveri* for heterologous *n*-butanol and *n*-hexanol production. Appl Environ Microbiol 92:e0005826. doi: 10.1128/aem.00058-26

Schmidt T, Friehs K, Flaschel E (1996) Rapid determination of plasmid copy number. Journal of Biotechnology 49:219–229. doi: 10.1016/0168-1656(96)01519-2

Schneider M, Bäumler M, Lee NM, Weuster-Botz D, Ehrenreich A, Liebl W (2021) Monitoring co-cultures of Clostridium carboxidivorans and Clostridium kluyveri by fluorescence in situ hybridization with specific 23S rRNA oligonucleotide probes. Syst Appl Microbiol 44:126271. doi: 10.1016/j.syapm.2021.126271

Schneider MI (2024) Entwicklung von molekularbiologischen Werkzeugen für den sekundären Gärer *Clostridium kluyveri*. PhD Thesis, Technical University of Munich

Schöllkopf AI, Almeida L, Krammer K, Rivero CG, Liebl W, Ehrenreich A (2025) Deletion of atypical type II restriction genes in *Clostridium cellulovorans* using a Cas9-based gene editing system. Appl Microbiol Biotechnol 109:31. doi: 10.1007/s00253-025-13404-6

Seedorf H, Fricke WF, Veith B, Brüggemann H, Liesegang H, Strittmatter A, Miethke M, Buckel W, Hinderberger J, Li F, Hagemeier C, Thauer RK, Gottschalk G (2008) The genome of *Clostridium kluyveri*, a strict anaerobe with unique metabolic features. Proc Natl Acad Sci U S A 105:2128–2133. doi: 10.1073/pnas.0711093105

Spirito CM, Richter H, Rabaey K, Stams AJM, Angenent LT (2014) Chain elongation in anaerobic reactor microbiomes to recover resources from waste. Curr Opin Biotechnol 27:115–122. doi: 10.1016/j.copbio.2014.01.003

Tanner RS (2007) Cultivation of Bacteria and Fungi. In: Hurst CJ, Crawford RL, Garland JL, Lipson DA, Mills AL, Stetzenbach LD (ed) Manual of Environmental Microbiology. Wiley, pp 69–78

Topp S, Reynoso CMK, Seeliger JC, Goldlust IS, Desai SK, Murat D, Shen A, Puri AW, Komeili A, Bertozzi CR, Scott JR, Gallivan JP (2010) Synthetic riboswitches that induce gene expression in diverse bacterial species. Appl Environ Microbiol 76:7881–7884. doi: 10.1128/AEM.01537-10

U.S. Food and Drug Administration (2025) Bacteriological Analytical Manual (BAM) Chapter 3: Aerobic Plate Count - May 2025 Edition, Silver Spring, MD

Vasu K, Nagaraja V (2013) Diverse functions of restriction-modification systems in addition to cellular defense. Microbiol Mol Biol Rev 77:53–72. doi: 10.1128/MMBR.00044-12

Whitehead PR, Brown NL (1985) A simple and rapid method for screening bacteria for type II restriction endonucleases: enzymes in *Aphanothece halophytica*. Arch. Microbiol. 141:70–74. doi: 10.1007/BF00446742

Williams DR, Young DI, Young M (1990) Conjugative plasmid transfer from *Escherichia coli* to *Clostridium acetobutylicum*. J Gen Microbiol 136:819–826. doi: 10.1099/00221287-136-5-819

Yang X, Xu M, Yang S-T (2016) Restriction modification system analysis and development of *in vivo* methylation for the transformation of *Clostridium cellulovorans*. Appl Microbiol Biotechnol 100:2289–2299. doi: 10.1007/s00253-015-7141-9

Yu M, Du Y, Jiang W, Chang W-L, Yang S-T, Tang I-C (2012) Effects of different replicons in conjugative plasmids on transformation efficiency, plasmid stability, gene expression and *n*-butanol biosynthesis in *Clostridium tyrobutyricum*. Appl Microbiol Biotechnol 93:881–889. doi: 10.1007/s00253-011-3736-y

