## Supplementary material for "Markerless deletion of restriction endonuclease genes in the chain-elongating bacterium *Clostridium kluyveri*": ESM, full uncropped gels

### Online Resource 1. Full uncropped gels and blots corresponding to the figures in the article.

Deletion of restriction-modification systems in the chain-elongating bacterium *Clostridium kluyveri* using markerless genome-editing methods


Andreas Abstreiter, Martina Schneider, Veronika Burgmaier, Simon Burzin, Aline Schöllkopf, Dirk Weuster-Botz, Wolfgang Liebl, Armin Ehrenreich

Corresponding author: Armin Ehrenreich, Technical University of Munich, Weihenstephaner Berg 3, 85354 Freising, Germany, Chair of Microbial Physiology, aehrenr@tum.de


Full uncropped gel corresponding to Fig. 1 (right, horizontally flipped). Note that the gel was horizontally flipped in the article.

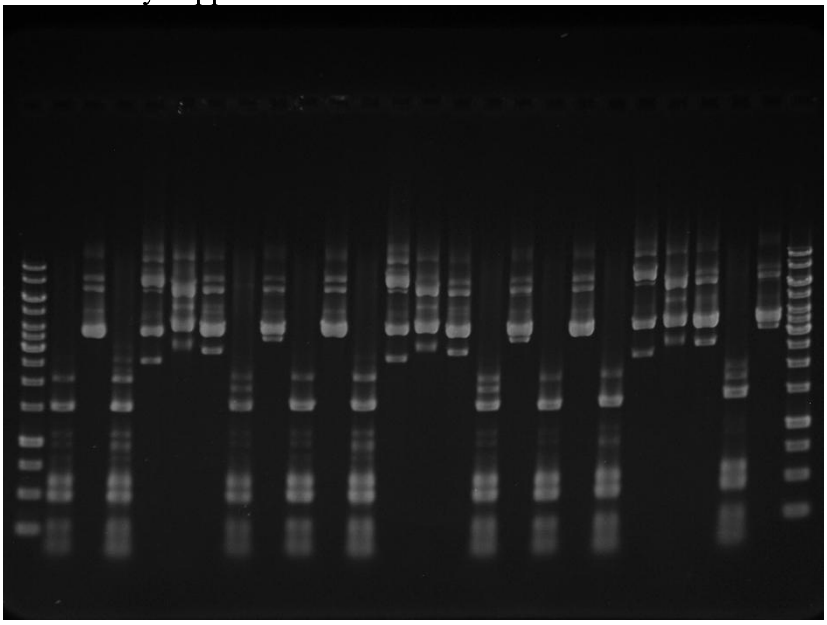

Full uncropped gel corresponding to Fig. 5a (right).

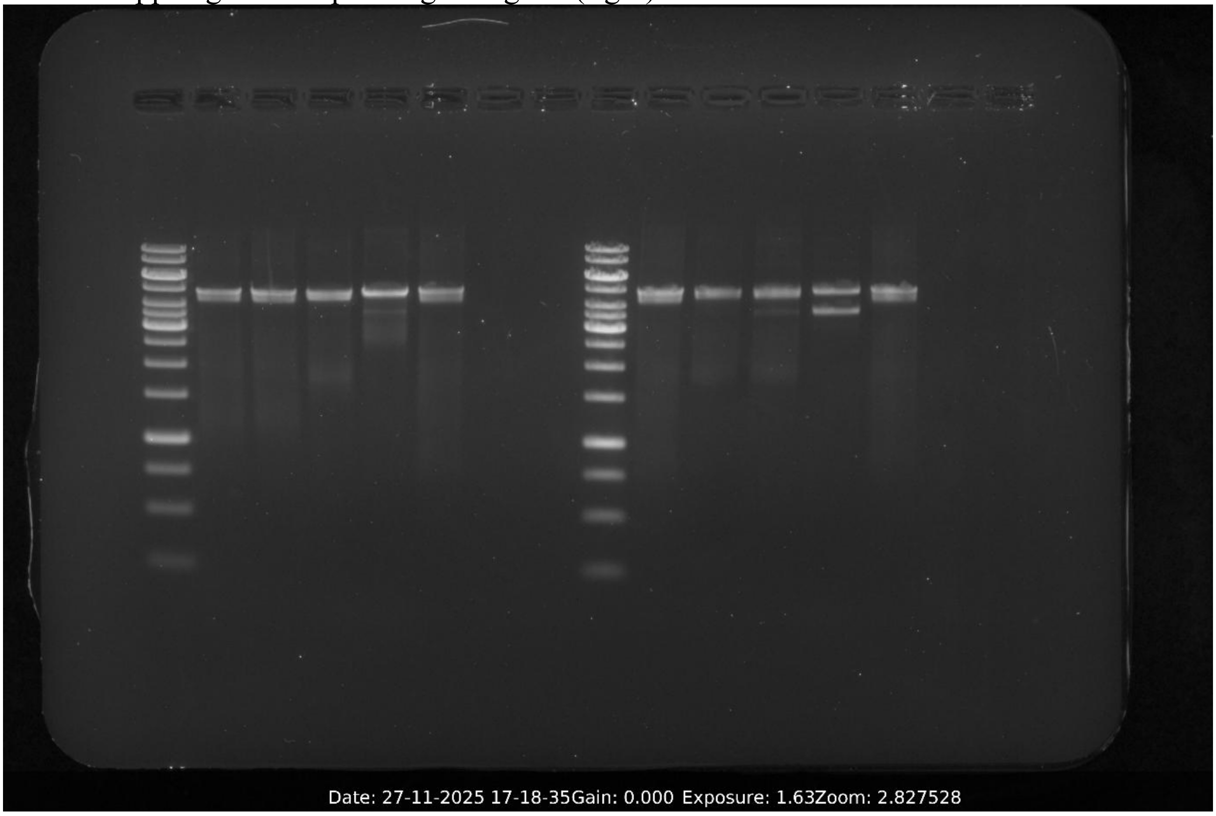


Full uncropped gel corresponding to Fig. 5b (left) and Fig. 5c (right).

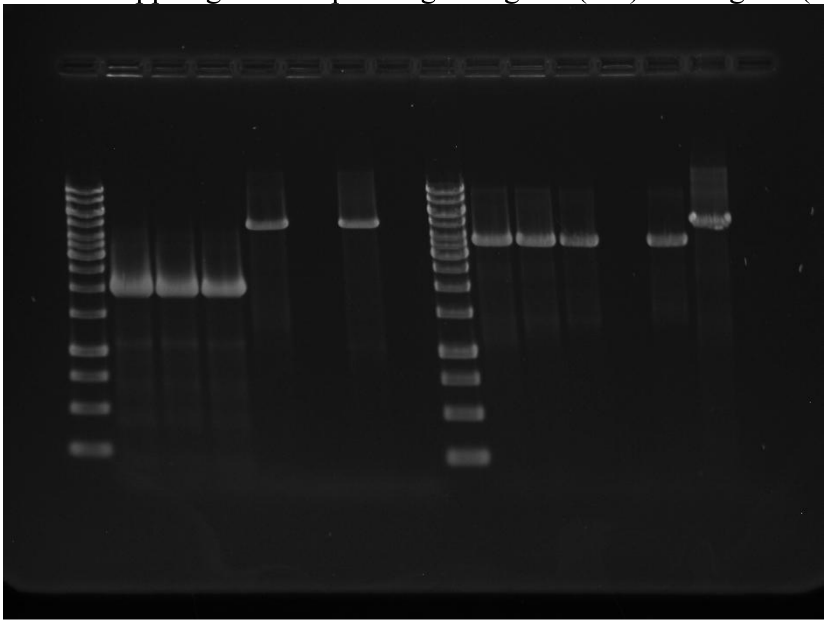

Full uncropped gel corresponding to Fig. 5d (left).

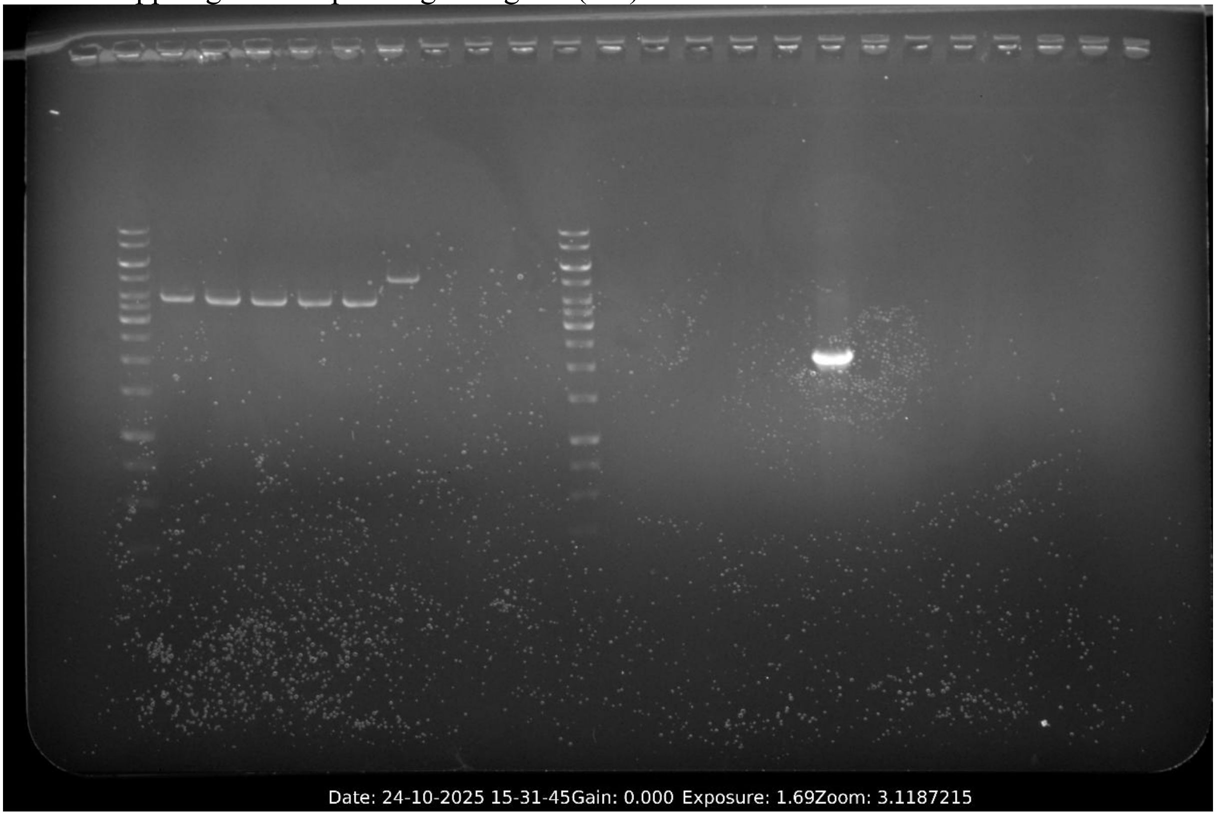


Full uncropped gel corresponding to Fig. 5e (right).

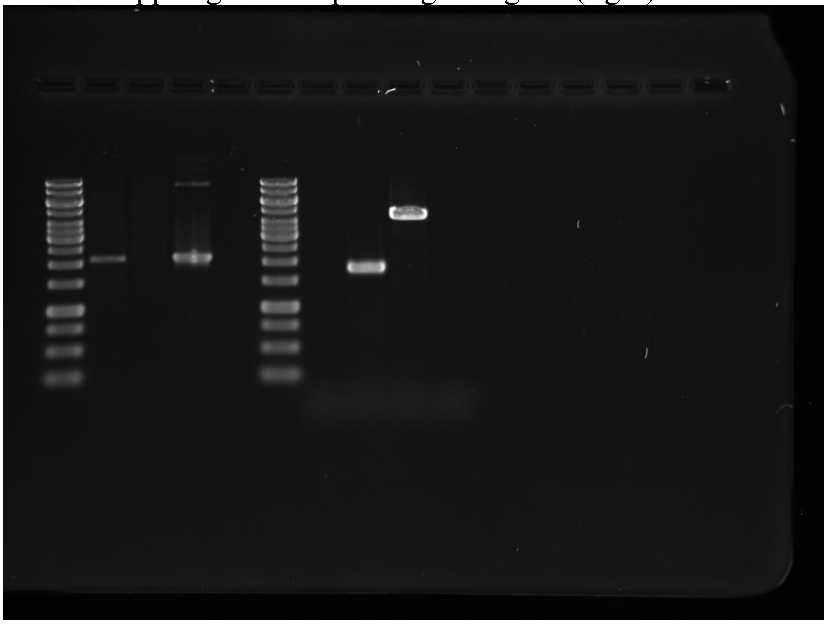
